# Indolyl glutarimides as alternative cereblon recruiters for molecular glue and PROTAC degraders

**DOI:** 10.64898/2026.12.14.773785

**Authors:** Xiao Wang, Ling Ge, Shanwen Yuan, Wei Zhan, Huan Liu, Tengjiang Zhong, Xuan Chen, Qi He, Sai Zhang, Miaoyuan Yang, Zongqun Zhang, Zhaojuan Liu, ChengWei Zhang, Anran Zhang, Xiaohui Zhang, Wanqiu Wang, Ran Ma, Zhuoyue Li, Xue Qiu, Chong Qin

**Author notes:** To whom correspondence should be addressed: Zhuoyue Li; Xue Qiu; Chong Qin. These authors contributed equally (Xiao Wang, Ling Ge, Shanwen Yuan, Wei Zhan).

## Abstract

CRBN is the most widely used E3 ligase for targeted protein degradation, yet most CRBN-recruiting degraders depend on immunomodulatory drug (IMiD) cores that hydrolyze rapidly, dissolve poorly and carry IKZF1/3 and SALL4 liabilities. Whether one non-IMiD core can systematically support both glue and PROTAC modalities remains unclear. We designed 18 electron-rich, low-polarity [6,5]-bicyclic heteroaryl glutarimides and identified indolyl glutarimides (IDGs), which bound CRBN with IC_50_ values of 51-74 nmol/L versus 1.6-8.7 μmol/L for IMiDs, dependent on His353 and indole planarity. B4 and B5 extended chemical half-life in culture medium from 3.8 h for pomalidomide to 22.5 and 16.1 h, and raised kinetic solubility 5- to 20-fold. Screening over 200 IDG-based candidate molecular glues yielded SWC-34. In quantitative proteomics, SWC-34 degraded only GSPT1 (DC_50_ = 22.6 nmol/L) and GSPT2. Cryo-EM of the GSPT1 complex revealed a direct interdomain contact between His353 and N-terminal Phe102 beside SWC-34’s *cis*-cyclobutyl ring. Replacing the original CRBN-recruiting unit with IDGs in BRD4, AR, IRAK4 and BTK PROTACs preserved potency, with improved CRBN binding kinetics and positive ternary cooperativity demonstrated in BRD4. In mice, SWC-34 showed 101% oral bioavailability at 10 mg/kg. Once-daily oral dosing at 3 mg/kg inhibited VCaP xenograft growth by 93%. IDGs provide an interchangeable CRBN-recruiting unit with improved developability across both modalities.

## Introduction

Targeted protein degradation (TPD) eliminates disease-driving proteins that resist conventional small-molecule inhibition, including transcription factors, scaffold proteins and non-enzymatic oncoproteins^1,2^. Among the E3 ligases used for this purpose, cereblon (CRBN), the substrate receptor of the CRL4^CRBN^ complex, has become the dominant platform: it supports both molecular glue degraders (MGDs) and proteolysis-targeting chimeras (PROTACs), and CRBN-recruiting agents now span approved drugs and a broad clinical pipeline^3–10^.

This dominance rests on a narrow chemical foundation. Almost every CRBN-recruiting degrader built to date uses an immunomodulatory drug (IMiD) core, thalidomide, lenalidomide or pomalidomide, as its recruiting unit^11^. The IMiD core is an effective CRBN anchor^12,13^, but it carries three liabilities that propagate into every degrader built on it. First, the imide- or lactam-containing architecture of classical IMiD scaffolds is prone to hydrolysis: pomalidomide has a chemical half-life of only 6.7 h in phosphate-buffered saline and 3.8 h in cell culture medium, so both *in vitro* assays and *in vivo* exposure are compromised by compound decomposition. Second, IMiD cores are poorly soluble, which constrains formulation and contributes to the high molecular weight, low permeability profile that limits oral PROTAC development^14^. Third, the IMiD cores intrinsically recruit a set of zinc-finger neosubstrates, notably IKZF1/3 and SALL4^15–18^, and these recruitments are often retained in PROTACs built from them^19^, producing off-target degradation that is a recognized source of clinical toxicity and teratogenicity^20,21^.

These liabilities are properties of the recruiting unit rather than of CRBN itself, which suggests they could be addressed by replacing the unit. Efforts in this direction have begun: heterocyclic glutarimides and dihydrouracils, including indole-containing scaffolds reported during the course of this study, have been reported as non-IMiD CRBN binders^22–24^, benzamide-type binders have been developed^25^, and the sensor-loop histidine has been addressed directly by covalent stapling^26^. These studies establish that alternative chemotypes can bind CRBN. What has not been established is whether an alternative recruiting unit can be substituted for the IMiD core across the degrader modalities that matter in practice, retaining or improving target engagement in both the molecular glue and the PROTAC setting while delivering measurable gains in chemical stability, solubility, selectivity and oral exposure. A recruiting unit is only useful to degrader programs if it is interchangeable in this sense.

Here we address that question with indolyl glutarimides (IDGs). We first show that an electron-rich, low-polarity [6,5]-bicyclic heteroaromatic core engages the CRBN sensor-loop residue His353 and raises binding affinity by more than an order of magnitude over IMiDs, and that this chemotype is substantially more stable and more soluble than pomalidomide. We then test interchangeability in both modalities: a focused IDG library yields SWC-34, a selective GSPT1/2 molecular glue degrader whose ternary complex we define by cryo-electron microscopy (cryo-EM) at 2.6 Å, and direct substitution of the IMiD unit in reference PROTACs against BRD4, androgen receptor (AR), IRAK4 and BTK retains nanomolar degradation activity. In the BRD4 system, IDG substitution also confers positive ternary cooperativity. Finally, we observed that the physicochemical advantages of the scaffold translated into favorable oral absorption and in vivo antitumor activity for both the representative molecular glue and the PROTAC degrader.

## Results

### Design of indolyl glutarimides as high-affinity, H353-engaging CRBN ligands

To replace the IMiD core we first asked which part of the CRBN pocket an alternative scaffold could exploit. Superposition of published binary and ternary CRBN structures showed that the sensor loop (residues approximately 341-361) rearranges substantially on ligand binding while the rest of the pocket remains largely conserved (Supplementary Fig. 1)^12,27–29^. Within this loop, Asn351 forms the conserved hydrogen bond to the succinimide or lactam carbonyl of IMiD ligands and acts as the binding anchor^12,13^. His353, in contrast, lies immediately adjacent to the ligand core, is conformationally flexible and forms only transient, weak interactions with IMiDs^30^. Because the imidazole of histidine is partially protonated and π-deficient at physiological pH, we reasoned that an electron-rich aromatic core would form stronger π-mediated interactions with His353, and that a low-polarity core would pack more favorably in the hydrophobic pocket^31,32^.

We therefore designed a focused library on three principles: retain the glutarimide pharmacophore for specific CRBN engagement; replace the phthalimide or isoindolinone with a low-polarity, electron-rich [6,5]-fused heteroaromatic core; and vary the glutarimide attachment geometry to modulate ligand trajectory within the pocket. The library comprised benzofuran (A), indole (B), indazole (C, D), benzimidazole (E) and benzoxazole (F) cores with glutarimide attached at the 4-, 5- or 6-position, with heteroaromatic OH and NH groups methylated to avoid unintended hydrogen-bond donors, giving 18 compounds (A4-F6; Fig. 1A).

**Figure 1.**
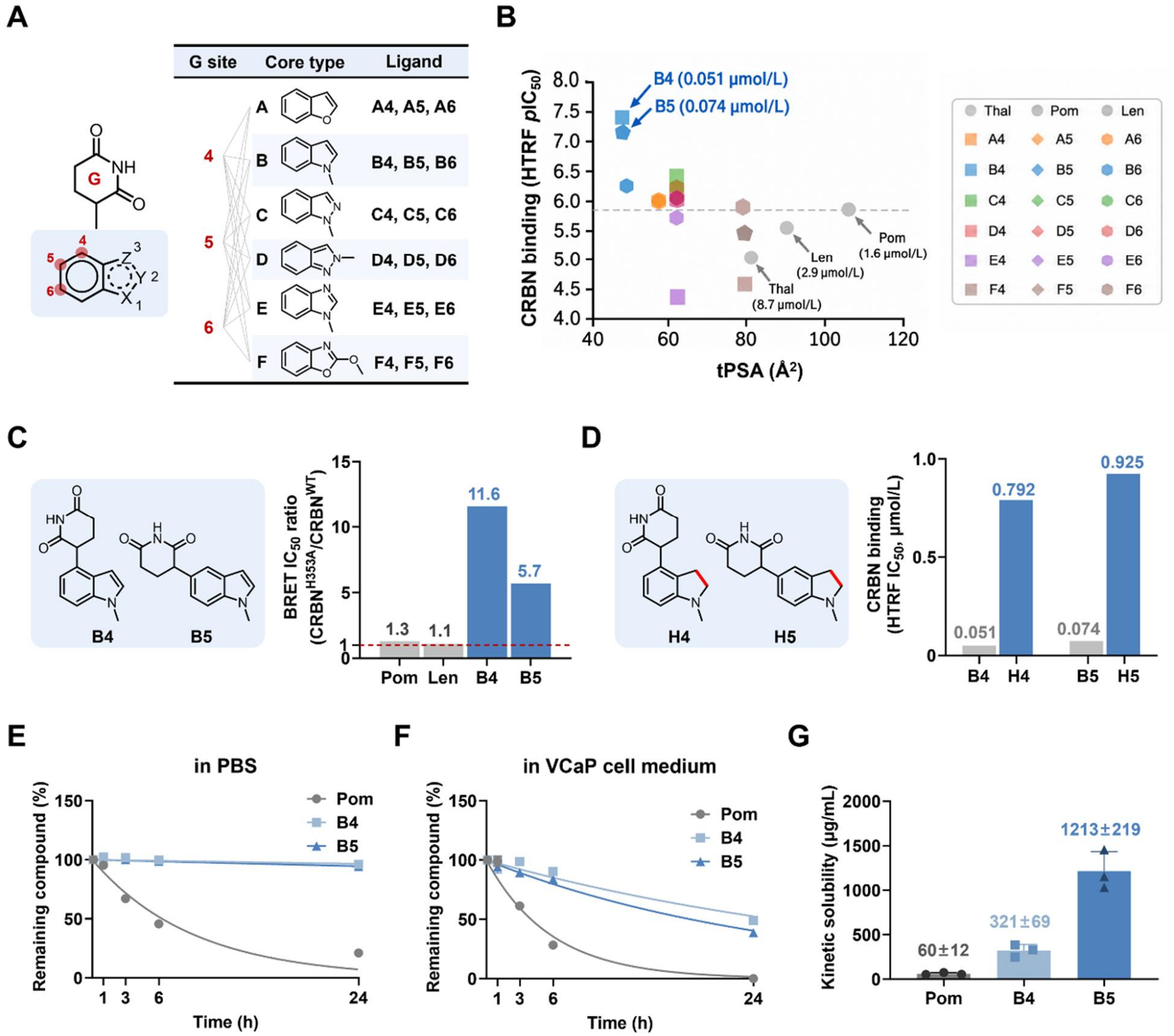
Discovery and characterization of H353-dependent IDG CRBN ligands with improved physicochemical properties. (A) Design of a focused library of [6,5]-fused heteroaromatic CRBN ligands. The glutarimide moiety, denoted as G, was attached at the 4-, 5-, or 6-position of each scaffold to generate compounds A4–F6. (B) Plot of CRBN binding (*p*IC_50_, HTRF assay) *vs.* topological polar surface area (tPSA) for ligands. (C) H353-dependent CRBN binding assessed by NanoBRET in CRBN-knockout HEK293T cells reconstituted with H353A or WT CRBN. (D) CRBN binding (HTRF IC_50_) of B4, B5, H4 and H5. (E, F) Chemical stability of pomalidomide, B4, and B5 in PBS and VCaP cell culture medium, respectively. (G) Kinetic aqueous solubility of pomalidomide, B4, and B5. HTRF and NanoBRET IC_50_ values were obtained by nonlinear regression (Supplementary Figs. 2 and 3). H353A/WT IC_50_ ratios were calculated as the ratio of the respective mean IC_50_ values. Data are presented as mean (HTRF, n = 2), mean ± SEM (NanoBRET and chemical stability, n = 3), or mean ± SD (solubility, n = 3), from independent replicates.

CRBN affinities were measured by homogeneous time-resolved fluorescence (HTRF) competition binding (Fig. 1B). Lower topological polar surface area generally correlated with improved binding, consistent with better fit of low-polarity aromatic systems in the hydrophobic pocket. Affinity also tracked the π-electron richness of the fused heteroaromatic system: the electron-rich pyrrolic indole cores (B series) bound most tightly, the furan- and pyrazole-containing cores (A, C, D) were intermediate, and the imidazole- and oxazole-containing cores (E, F) were substantially weaker. B4 and B5 were the strongest binders, with IC_50_ values of 51 and 74 nmol/L against 1.6-8.7 μmol/L for thalidomide, lenalidomide and pomalidomide in the same assay, a gain of more than an order of magnitude.

Two experiments established that this gain depends on His353 of CRBN. In CRBN-knockout HEK293T cells reconstituted with wild-type or H353A CRBN, the H353A mutation reduced NanoBRET binding of B4 and B5 by 11.6-fold and 5.7-fold respectively, while leaving pomalidomide and lenalidomide binding essentially unchanged (Fig. 1C), consistent with the weak His353 engagement reported for IMiDs^30^. Replacing the indole with the corresponding non-aromatic dihydroindole analogues H4 and H5 caused 15.5-fold and 12.5-fold losses in affinity (Fig. 1D), indicating that the planar, electron-rich indole system is required.

These data identify His353 as a ligand-addressable feature of the CRBN pocket that IMiDs do not exploit, and establish the indolyl glutarimide (IDG) core as a high-affinity CRBN recruiting unit that retains the glutarimide pharmacophore.

### IDG ligands are chemically more stable and markedly more soluble than IMiDs

Affinity alone does not make a recruiting unit useful. Because the IMiD core transmits its own hydrolytic instability and poor solubility to every degrader built on it, we next asked whether the IDG core improves these properties.

B4 and B5 were substantially more stable than pomalidomide in both aqueous buffer and culture medium. In PBS, both compounds showed chemical half-lives greater than 24 h compared with 6.7 h for pomalidomide (Fig. 1E). In cell culture medium the difference was larger in relative terms: B4 and B5 had half-lives of 22.5 and 16.1 h against 3.8 h for pomalidomide (Fig. 1F), a four- to sixfold improvement. The medium measurement is the more consequential of the two, because a 3.8 h half-life means that a substantial fraction of an IMiD-based compound has decomposed over the course of a standard 16-24 h degradation assay.

Kinetic aqueous solubility showed a comparable separation. B4 and B5 reached 321 and 1213 μg/mL against 60 μg/mL for pomalidomide (Fig. 1G), corresponding to 5- and 20-fold increases. Replacing a phthalimide or isoindolinone with a methylated indole therefore improves solubility while also increasing CRBN affinity, which is not the trade-off that would be expected from adding hydrophobic aromatic surface, and reflects the fact that the gain in affinity derives from defined π-mediated contacts rather than from general lipophilicity.

These properties are the practical basis of the interchangeability tested in the following sections. They predict that IDG-based degraders should behave more reproducibly in cellular assays and may provide a more favorable physicochemical basis for oral drug development than their IMiD-based counterparts.

### An IDG molecular glue, SWC-34, is a potent and highly selective GSPT1/2 degrader

We first tested the IDG core in the molecular glue setting, where the recruiting unit contributes directly to the neosubstrate interface and is therefore the harder of the two modalities to substitute. We constructed an in-house library of more than 200 IDG derivatives by appending structurally diverse tail segments at the N1 and C2 positions of the B4 and B5 indole cores, and screened for antiproliferative activity across 18 cancer cell lines followed by CRBN-dependency validation of active compounds (Fig. 2A). This yielded SWC-34, which showed nanomolar antiproliferative activity in 15 of the 18 lines tested, with its antiproliferation shown to be CRBN-dependent (Fig. 2B, C).

**Figure 2.**
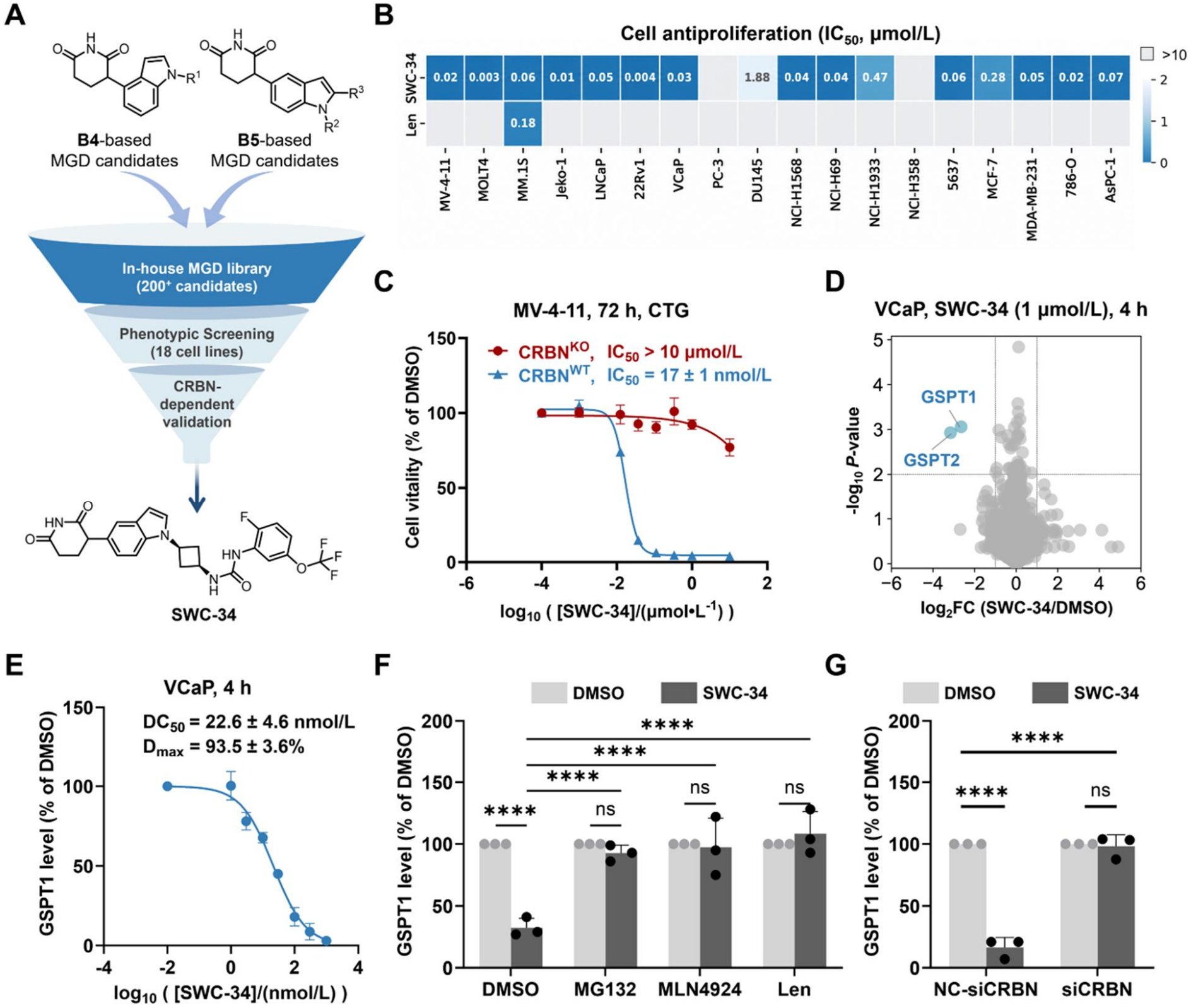
Discovery and functional characterization of SWC-34 as a potent and selective GSPT1/2 molecular glue degrader. (A) Workflow for the discovery of SWC-34. (B) Heatmap of antiproliferative activities (IC_50_) of SWC-34 and lenalidomide (Len) across 18 cancer cell lines following 72 h treatment, assessed by CellTiter-Glo (CTG) assays (Supplementary Fig. 4). (C) CRBN-dependent antiproliferative activity of SWC-34 in WT and CRBN-knockout MV-4-11 cells following 72 h treatment by CTG assay. (D) Quantitative proteomic profiling of VCaP cells treated with SWC-34 (1 μmol/L) for 4 h (n = 3; 7,925 quantified proteins). Proteins with log_2_FC ≤ −1 and *P* ≤ 0.01 are highlighted in light blue. (E) Quantification of concentration-dependent GSPT1 degradation in VCaP cells following 4 h treatment with SWC-34. (F) Effects of MG132, MLN4924, and Len pretreatment on SWC-34-induced GSPT1 degradation. (G) Effect of siRNA-mediated CRBN knockdown on SWC-34-induced GSPT1 degradation. Corresponding Western blots for (E–G) are provided in Supplementary Fig. 5. Data in (C) and (E–G) are presented as mean ± SEM from three biologically independent experiments. Statistical significance was determined by two-way ANOVA followed by Dunnett’s multiple comparisons test. \*\*\*\**P* < 0.0001; ns, not significant.

Quantitative proteomic profiling defined the selectivity of SWC-34. In VCaP cells treated with 1 μmol/L compound for 4 h, GSPT1 and GSPT2 were the only proteins significantly downregulated (log_2_FC ≤ -1, *P* ≤ 0.01) among 7,925 quantified proteins (Fig. 2D). Western blotting confirmed dose-dependent GSPT1 degradation with a DC_50_ of 22.6 nmol/L (Fig. 2E). Degradation was abolished by pre-treatment with the proteasome inhibitor MG132, the neddylation inhibitor MLN4924 or competing lenalidomide, and by siRNA-mediated CRBN knockdown (Fig. 2F, G), establishing that SWC-34 acts through CRBN and the ubiquitin-proteasome system.

### The SWC-34–GSPT1 complex retains the glutarimide anchor and features a His353–Phe102 interdomain contact

To understand why the IDG core functions as a substitute recruiting unit, and what distinguishes the resulting ternary complex, we determined the cryo-EM structure of the DDB1^ΔBPB^-CRBN-SWC-34-GSPT1 complex. A composite map was obtained by merging a global reconstruction at 2.6 Å with a 3.16 Å local reconstruction of the ternary interface (Fig. 3A, Supplementary Fig. 6 and Supplementary Table 3), from which an atomic model with a well-defined interface was built (Fig. 3B).

**Figure 3.**
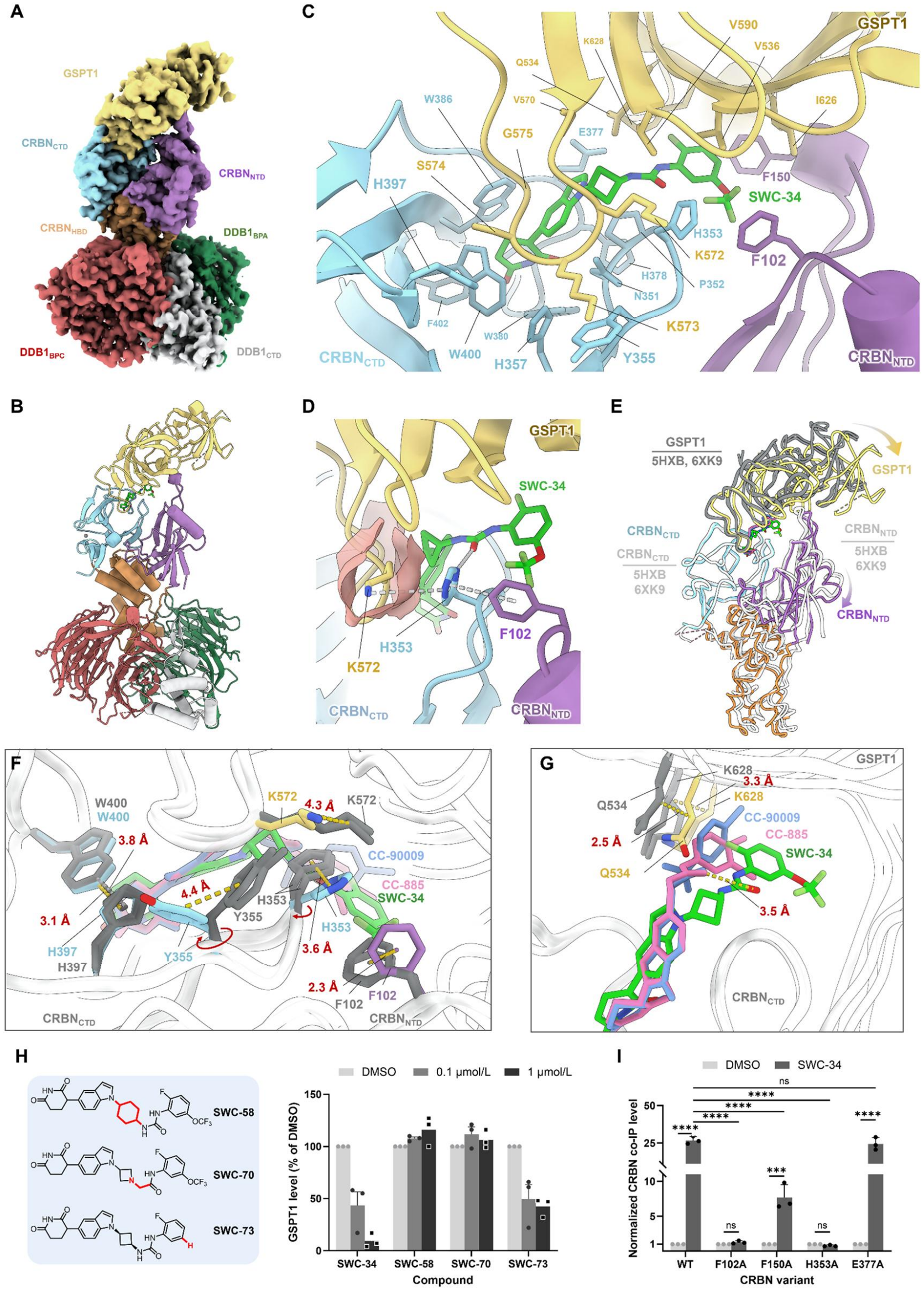
Structural basis of SWC-34-mediated GSPT1 recruitment and characterization of the remodeled CRBN ternary interface. (A) The cryo-EM structure of DDB1^ΔBPB^–CRBN–SWC-34–GSPT1 ternary complex (EMDB: EMD-67279). (B) Atomic model built from the cryo-EM reconstruction (PDB: 9XUX). (C) Close-up view of the SWC-34-binding interface, with key interacting residues shown as sticks. (D) Detailed view of H353 repositioning within the CRBN sensor loop, highlighting its hydrogen bond with the SWC-34 urea group, T-shaped aromatic interaction with CRBN F102, and potential water-mediated hydrogen-bonding network with GSPT1 K572. (E) Superposition of the SWC-34-, CC-885- (PDB: 5HXB), and CC-90009-induced (PDB: 6XK9) ternary complexes aligned on the CRBN CTD, highlighting differences in GSPT1 positioning and CRBN NTD orientation. DDB1 is omitted for clarity. (F, G) Structural comparison of the residue conformations and ligand-binding modes among these three ternary complexes. Gray residues represent the CC-885- and CC-90009-induced complexes, whereas colored residues represent the SWC-34-induced complex. (H) Chemical structures of SWC-34 analogues and their effects on GSPT1 degradation in VCaP cells following 6 h of treatment (0.1 or 1 μmol/L). (I) Quantification of SWC-34-induced association of CRBN variants with HA-GSPT1 by co-immunoprecipitation (co-IP), normalized to the corresponding DMSO controls. Corresponding Western blots for (H) and (I) are provided in Supplementary Fig. 7, respectively. Data in (H) and (I) are presented as mean ± SEM from three biologically independent experiments. Statistical significance was determined by two-way ANOVA followed by Dunnett’s multiple comparisons test. \*\*\**P* < 0.001, \*\*\*\**P* < 0.0001; ns, not significant.

The structure explains the interchangeability observed in the binding assays. The IDG core occupies the canonical tri-tryptophan hydrophobic pocket, and the glutarimide forms the conserved hydrogen bonds to CRBN His378 and Trp380 that anchor IMiD ligands (Fig. 3C)^12,13^. The IDG core therefore preserves the entire canonical anchoring geometry of the IMiD pharmacophore while presenting a different aromatic surface to the sensor loop.

His353 in the CRBN C-terminal domain (CTD) points away from the SWC-34 indole and packs against Phe102 in the N-terminal domain (NTD). In the fitted model (PDB 9XUX), the two aromatic rings are closest at His353 Nε2 and Phe102 Cζ (3.3 Å). Their planes meet at approximately 85°, consistent with a direct, edge-to-face contact across the domain interface (Fig. 3D). His353 also lies within hydrogen-bonding distance of the SWC-34 urea, with a possible water-mediated connection to GSPT1 Lys572. Structural superposition of the SWC-34-, CC-885-, and CC-90009-induced ternary complexes (PDB: 9XUX, 5HXB and 6XK9) aligned on the CRBN CTD revealed that all three complexes recruit GSPT1 on the same face of CRBN but differ in GSPT1 positioning and CRBN NTD orientation (Fig. 3E)^33,34^. Associated local changes include outward movement of Tyr355, compaction of the tri-tryptophan pocket and a shift of the SWC-34 tail toward the NTD (Fig. 3F, G). Notably, the *cis*-cyclobutyl ring of SWC-34 occupies the space occupied by the His353 side chain in the CC-885- and CC-90009-bound structures, consistent with steric displacement toward Phe102. In the deposited models of the latter two complexes, the closest ring atoms of His353 and Phe102 are 4.9–5.3 Å apart. These structural differences highlight distinct local packing at the CRBN NTD–CTD boundary despite the conserved overall mode of GSPT1 recruitment.

The activity of SWC-34 analogues was sensitive to changes in the ring adjacent to His353. Replacing the compact *cis*-cyclobutyl ring with the bulkier cyclohexyl analogue (SWC-58) abolished GSPT1 degradation entirely. Moving one urea NH into the cyclobutyl ring (SWC-70) also abolished activity, consistent with the observed hydrogen bond to GSPT1 Gln534. Removal of the distal trifluoromethoxy group (SWC-73) reduced maximal degradation (Fig. 3H). The steric window for productive assembly is therefore narrow, which is consistent with the restricted degradation profile observed in the proteomic analysis.

CRBN mutagenesis gave an interface dependence distinct from that of IMiD-based glues. Substitution of either contact residue (H353A or F102A) impaired SWC-34-induced CRBN association with GSPT1 in the co-immunoprecipitation assay, whereas F150A, which is important for CC-885 activity^33^, had only a moderate effect and E377A had no significant effect (Fig. 3I). This pattern indicates that SWC-34 and CC-885 depend on different CRBN surface features to recruit the same neosubstrate, and is consistent with the selectivity difference between the two chemotypes.

### IDG cores are interchangeable recruiting units in PROTACs across four targets

We next tested substitution in the PROTAC setting, where the recruiting unit must support ternary complex formation with a target engaged by a separate warhead. We replaced the original CRBN-recruiting scaffolds of reference PROTACs against BRD4, AR, IRAK4 and BTK with the B4 and B5 IDG scaffolds, keeping the warhead unchanged, and generated a panel of IDG-based PROTACs (Fig. 4A).

**Figure 4.**
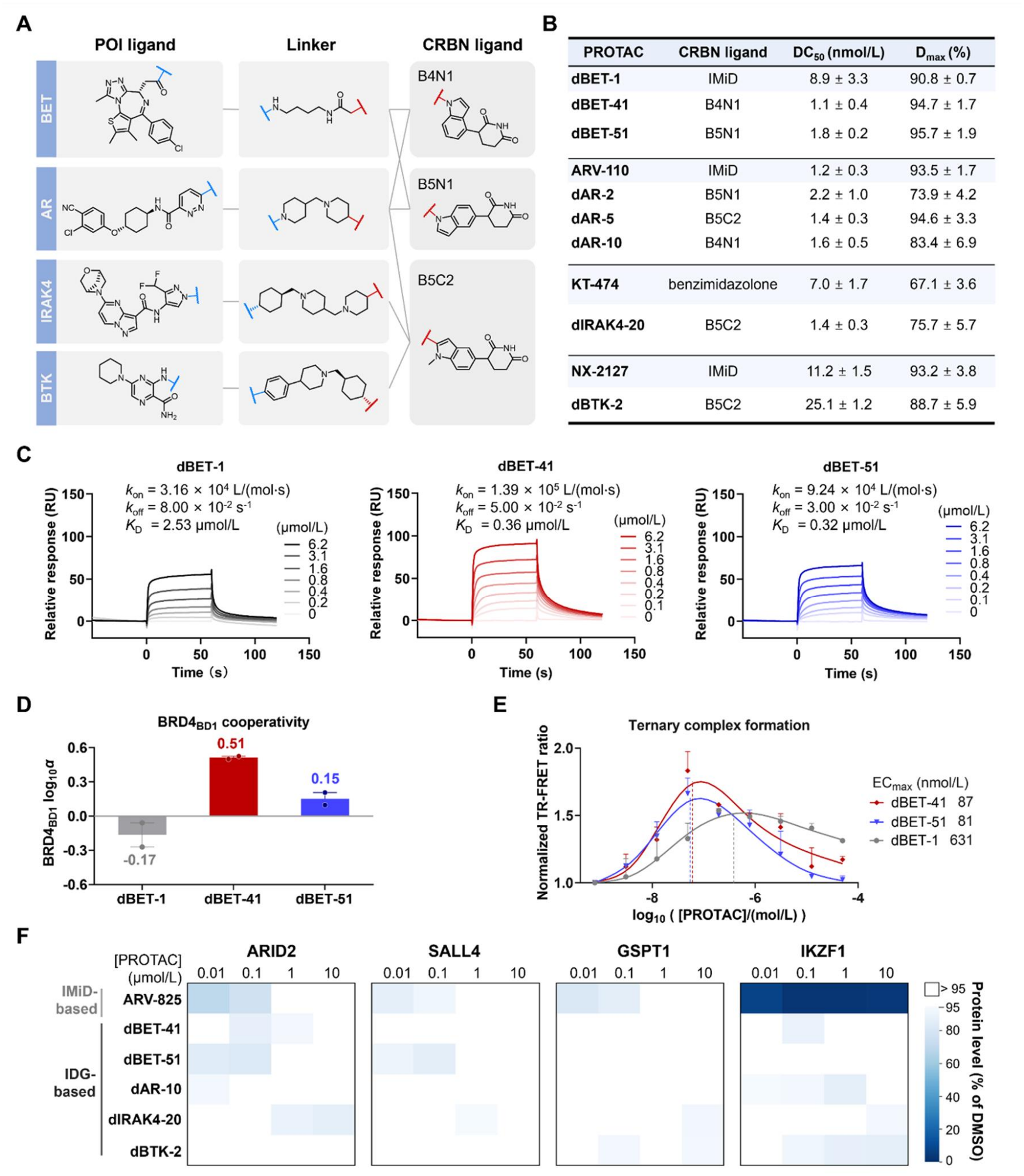
Functional and kinetic characterization of IDG-based PROTACs. (A) Modular design of IDG-based PROTACs by replacing the CRBN-recruiting scaffolds of reference degraders. POI, protein of interest. (B) Degradation potencies and maximal degradation of reference and IDG-based PROTACs were determined by Western blotting. Data represent mean ± SEM from three biologically independent experiments (Supplementary Fig. 8). (C) SPR sensorgrams of dBET-1, dBET-41, and dBET-51 binding to immobilized CRBN CTD. Association and dissociation rate constants (*k*_on_ and *k*_off_) and equilibrium dissociation constants (*K*_D_) were determined using a 1:1 binding model. (D) Cooperativity of dBET-1, dBET-41, and dBET-51 in BRD4_BD1_ recruitment, expressed as log_10_*α*, where *α* is the ratio of the binary to ternary equilibrium dissociation constants for CRBN binding, determined by HTRF assays. (E) Concentration-dependent formation of CRBN–PROTAC–BRD4_BD1_ ternary complexes measured by TR-FRET. EC_max_ denotes the PROTAC concentration yielding the maximal TR-FRET signal. Data in (D) and (E) are presented as mean ± range from two independent experiments. (F) Heatmaps of CRBN neosubstrate degradation profiles of representative IMiD- and IDG-based PROTACs. Relative protein levels of ARID2, SALL4, GSPT1, and IKZF1 were quantified by Western blotting. Data represent mean values from three biologically independent experiments (Supplementary Fig. 11).

IDG-based PROTACs achieved nanomolar degradation potencies across all four targets (Fig. 4B). The B4-based BRD4 degrader dBET-41 reached a DC_50_ of 1.1 nmol/L against 8.9 nmol/L for the IMiD-based dBET-1^35^, an 8-fold improvement over that first-generation reference. The B4- and B5-based AR degraders dAR-10, dAR-2 and dAR-5 gave DC_50_ values of 1.4-2.2 nmol/L, comparable to the clinical AR PROTAC ARV-110^36^ (1.2 nmol/L). IDG-based PROTACs against IRAK4 and BTK were evaluated alongside the benchmark degraders KT-474^37^ and NX-2127^38^. Taken together, these results indicate that replacing the recruiting unit can preserve or improve degradation potency.

Surface plasmon resonance (SPR) showed that the substitution improves CRBN binding kinetics in the PROTAC context. Against immobilized CRBN CTD, dBET-41 and dBET-51 associated 4.4- and 2.9-fold faster (*k*_on_) and dissociated 1.6- and 2.7-fold more slowly (*k*_off_) than dBET-1, giving equilibrium dissociation constants (*K*_D_) of 0.36 and 0.32 μmol/L against 2.53 μmol/L (Fig. 4C).

The substitution also changed ternary complex cooperativity, a key determinant of PROTAC potency and selectivity^39–41^. In HTRF binary and ternary binding assays (Supplementary Fig. 9), dBET-41 and dBET-51 showed positive cooperativity (log_10_*α* = 0.51 and 0.15; Fig. 4D) whereas dBET-1 was slightly negatively cooperative (log_10_*α* = -0.17), and the IDG-based compounds reached maximal ternary assembly at substantially lower concentrations (EC_max_ ≈ 80-90 nmol/L against 631 nmol/L; Fig. 4E). Notably, despite nearly identical binary CRBN affinities, dBET-41 and dBET-51 differed in cooperativity, which tracked with exit vector orientation: B4 directs the linker outward from the pocket and tolerates both flexible and rigid linkers, whereas B5 adopts a rim-oriented trajectory that is sensitive to attachment site and linker constraints (Supplementary Fig. 10). Exit vector geometry is thus a tunable variable within the IDG series, independent of binary affinity.

Finally, we assessed off-target degradation of IMiD-associated neosubstrates (IKZF1, SALL4, GSPT1, ARID2) across a concentration range of 0.01–10 μmol/L. The IMiD-based PROTAC ARV-825^42^ induced substantial IKZF1 degradation, whereas dBET-41, dBET-51, dAR-10, dIRAK4-20 and dBTK-2 retained more than 85% of all four off-target substrates (Fig. 4F). Although the linker and its exit vector can also influence off-target degradation by PROTACs, this comparison suggests that IDG recruiting units have a low propensity to promote degradation of the neosubstrates tested.

### IDG-based degraders show favorable oral pharmacokinetics and in vivo antitumor efficacy

The stability and solubility gains observed for B4 and B5 predict improved oral exposure. We tested this for one compound from each modality: the GSPT1-targeting molecular glue SWC-34 and the AR-targeting PROTAC dAR-10.

Pharmacokinetic analysis in ICR mice confirmed the prediction in both cases (Fig. 5A and Supplementary Fig. 12A). SWC-34 was rapidly absorbed (*T*_max_ = 0.50 h), reached a peak plasma concentration of 2,257 ng/mL and showed essentially complete oral bioavailability (*F* = 101%). dAR-10 also had favorable oral properties, with *F* = 73%, AUC_0-t_ = 6,428 h·ng/mL and prolonged circulation (*T*_1/2_ = 15.51 h, MRT_inf_ = 26.66 h), exceeding values reported for many IMiD-based AR PROTACs^43–45^. Oral profiling across higher dose levels showed sustained, dose-dependent exposure for both compounds (Supplementary Fig. 12B). Complete oral bioavailability is uncommon for either modality and is consistent with a recruiting unit that neither hydrolyses appreciably during absorption nor limits dissolution.

**Figure 5.**
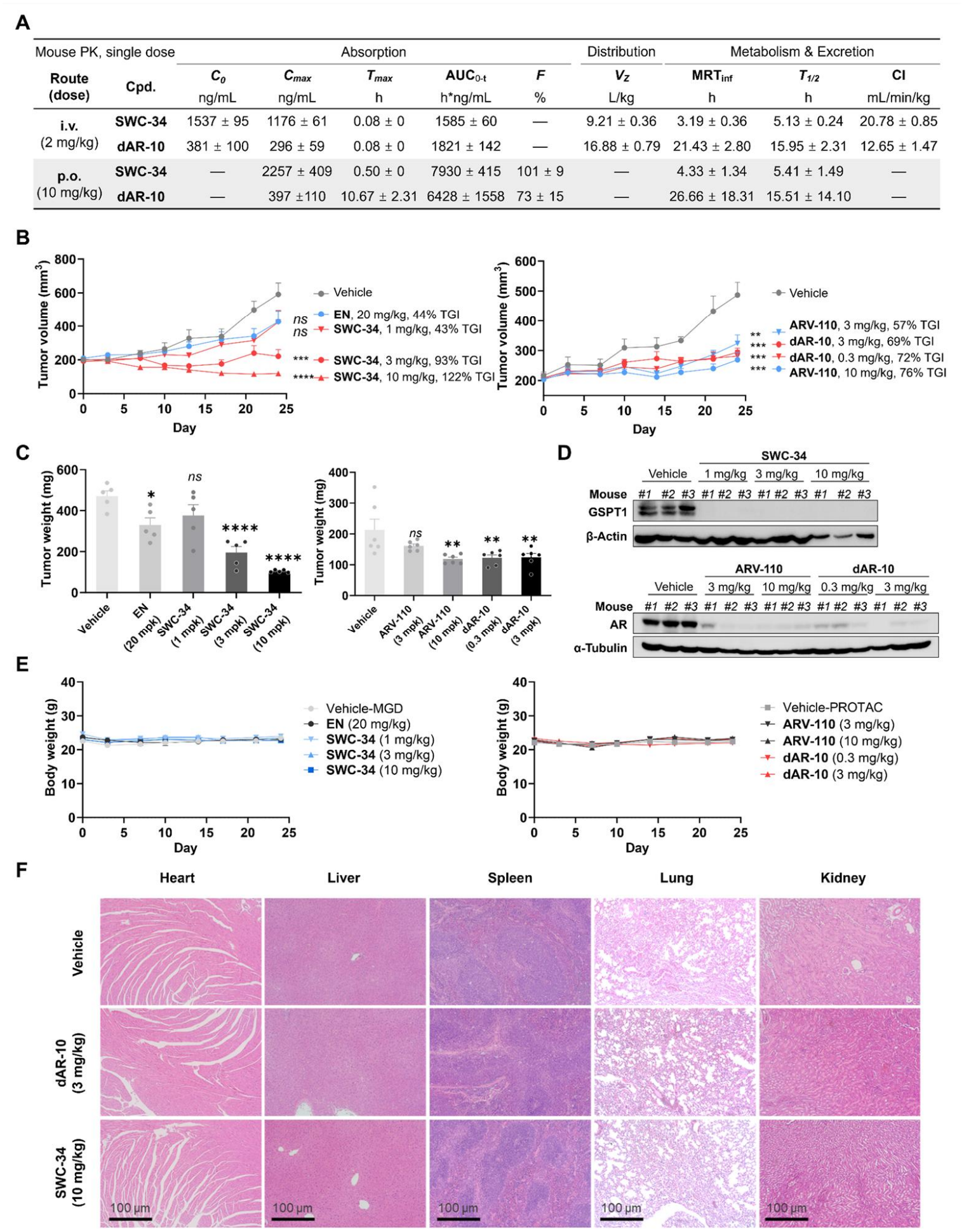
Pharmacokinetic profiles and antitumor efficacy of SWC-34 and dAR-10 *in vivo*. (A) Pharmacokinetic profiles of SWC-34 and dAR-10 in ICR mice following intravenous (i.v., 2 mg/kg) or oral (p.o., 10 mg/kg) administration. Pharmacokinetic parameters were calculated using WinNonlin (n = 3). (B) Tumor growth curves in castrated mice bearing VCaP xenografts following once-daily oral administration of SWC-34 (n = 5) or dAR-10 (n = 6). Tumor growth inhibition (TGI) is expressed as mean percentages. (C) Tumor weights at the treatment endpoint. (D) Western blot analysis of GSPT1 degradation induced by SWC-34 and AR degradation induced by dAR-10 and ARV-110 in tumor tissues. (E) Body weight changes during treatment. (F) Representative hematoxylin and eosin (H&E)-stained heart, liver, spleen, lung and kidney sections. Quantitative data are presented as mean ± SEM unless otherwise indicated. Statistical significance in (B) and (C) was determined by one-way ANOVA followed by Sidak’s multiple comparisons test against the corresponding vehicle groups, using endpoint tumor volumes (Day 24) and tumor weights, respectively. \**P* < 0.05, \*\**P* < 0.01, \*\*\**P* < 0.001, \*\*\*\**P* < 0.0001; ns, not significant.

We then evaluated antitumor efficacy in a castrated VCaP xenograft model of castration-resistant prostate cancer, in which both GSPT1 degradation and AR targeting have established therapeutic rationale^44,46^. With once-daily oral dosing, SWC-34 produced dose-dependent tumor growth inhibition, reaching 93% TGI at 3 mg/kg and tumor regression at 10 mg/kg, compared with 44% TGI for enzalutamide at 20 mg/kg (Fig. 5B). dAR-10 achieved 72% TGI at 0.3 mg/kg and was comparable to ARV-110 dosed at 10 mg/kg (76% TGI; Fig. 5B). Endpoint tumor weights were significantly reduced for both compounds (Fig. 5C and Supplementary Fig. 12C), and efficacy correlated with target degradation in tumor tissue (Fig. 5D), confirming an on-target mechanism.

Both compounds were well tolerated over the 24-day treatment period, with no significant body weight loss (Fig. 5E), no treatment-associated changes in major organ weights (Supplementary Fig. 12D) and no treatment-related histopathological abnormalities in heart, liver, spleen, lung or kidney (Fig. 5F).

These results close the chain set out in section of the chemical stability and solubility of the IDG recruiting unit translate into oral exposure, and that exposure supports antitumor efficacy at low oral doses in both the molecular glue and the PROTAC modality.

## Discussion

The CRBN recruiting unit has been treated as a fixed component of degrader design. This work shows that it is not. An indolyl glutarimide core can be substituted for the IMiD core in both the molecular glue and the PROTAC modality, across five neosubstrate or target systems, with retained or improved potency and with measurable gains in chemical stability, aqueous solubility, ternary cooperativity and oral exposure. For degrader programs, the practical consequence is that the liabilities carried by the IMiD core are addressable by substitution rather than by linker or warhead optimization alone.

The physicochemical result deserves emphasis because of a methodological implication. A 3.8 h half-life for pomalidomide in culture medium means that IMiD-based compounds decompose substantially over the course of standard degradation assays, so reported DC_50_ and D_max_ values for this class may reflect a declining effective concentration. Replacing the recruiting unit raised the medium half-life to 16-22 h, which removes this confound and may account for part of the potency difference we observed. A recruiting unit that is stable on the timescale of the assay is a prerequisite for interpreting degradation kinetics, independent of any therapeutic consideration.

Several alternative CRBN chemotypes have been reported, and our contribution should be read against them. Heterocyclic glutarimides and dihydrouracils, including indole-containing scaffolds reported during the course of this study, have been described as non-IMiD CRBN binders^22,23^, and a dihydrouracil ligand has been shown to mitigate IMiD-associated liabilities in a heterobifunctional degrader^24^. Benzamide-type CRBN binders have been developed^25^, and the sensor-loop histidine has previously been addressed directly, by covalent stapling through sulfur-heterocycle exchange^26^. What has not previously been shown, and what this work provides, is a systematic test of interchangeability: a single alternative recruiting unit evaluated in both degrader modalities, against four PROTAC targets and one glue neosubstrate, with a ternary complex structure, matched physicochemical comparison and oral in vivo validation in each modality. The question we answer is not whether a non-IMiD scaffold can bind CRBN, but whether one can replace the IMiD unit in practice.

SWC-34 illustrates how a replacement recruiting unit can preserve CRBN recognition while changing the interface around the same neosubstrate. The glutarimide retains the canonical tri-tryptophan anchoring and the His378/Trp380 hydrogen bonds. Beside the exposed cis-cyclobutyl ring, the sensor loop makes a direct His353–Phe102 contact between CRBN domains. This geometry suggests that a substituent on the exposed side of the glue can influence GSPT1 recruitment through packing between CRBN domains. The published CC-885 and CC-90009 models^33,34^ show a different His353 orientation, although they do not exclude less populated side-chain conformations. Together with the narrow steric tolerance revealed by the cyclobutyl-to-cyclohexyl substitution, this suggests that SWC-34 and IMiD-based glues depend on different CRBN surface features to recruit the same neosubstrate, and that the restricted degradation profile of SWC-34 may follow from this narrower interface requirement. CRBN conformational plasticity is increasingly recognized as a determinant of neosubstrate recruitment^27,39,47^, and our data indicate that the recruiting unit itself can select among the available interface geometries.

The H353A and F102A results support a contribution from both sides of the interface to GSPT1 association. Changes in ligand occupancy could also affect the mutant signals. Whether altering this interdomain contact is sufficient to change which proteins CRBN recruits remains open. Establishing that would require demonstrating recruitment of a substrate inaccessible to IMiD-based glues, a possibility we will explore in future studies. We also note that the comparison with CC-885 and CC-90009 rests partly on published structures and reported mutational sensitivities^33,34^ rather than on measurements made alongside ours, and that the SPR analysis used the CRBN C-terminal domain, which may not capture contributions from other CRBN domains to PROTAC binding^48^.

Together, these findings establish indolyl glutarimides as CRBN recruiters for both molecular glues and PROTACs. SWC-34 and dAR-10 illustrate how this scaffold can support oral activity in mice through distinct mechanisms of target recruitment.

## Methods

### Chemistry

Detailed synthetic procedures and full chemical characterization, including ¹H and ¹³C NMR and high-resolution mass spectra, will be provided in the Supplementary Information upon peer-reviewed publication.

### Reagents, cell lines and antibodies

Supplementary Table 1 lists the plasmids, siRNA sequence and antibodies used in this study.

PC-3, DU145, NCI-H1568, NCI-H1933 and NCI-H69 cells were obtained from Procell. 5637, 22Rv1, LNCaP, VCaP, MOLT4, MM.1S, Jeko-1, 786-O and AsPC-1 cells were obtained from the Shanghai Cell Bank of the Chinese Academy of Sciences. MDA-MB-231, MCF-7 and NCI-H358 cells were purchased from the American Type Culture Collection. HEK293T-CRBN knockout (CRBN^-/-^) cells were obtained from Ubigene Biosciences. MV-4-11 and MV-4-11-CRBN knockout (CRBN^-/-^) cells were provided by Kyinno Biotechnology. All cell lines were routinely tested and confirmed to be free of mycoplasma contamination using a Mycoplasma Detection Kit (Yeasen Biotechnology). HEK293T-CRBN^-/-^, VCaP, MDA-MB-231 and MCF-7 cells were cultured in DMEM (Procell) supplemented with 10% fetal bovine serum (FBS, Procell). MOLT4, MM.1S, Jeko-1, MV-4-11, MV-4-11-CRBN^-/-^, NCI-H1568, NCI-H1933,

NCI-H358, NCI-H69, 5637, 22Rv1, LNCaP, 786-O and AsPC-1 cells were maintained in RPMI-1640 medium (Procell) supplemented with 10% FBS. DU145 cells were cultured in MEM (Procell) and PC-3 cells in Ham’s F-12K medium (Procell). All cells were maintained at 37 °C in a humidified incubator containing 5% CO_2_. THP-1 cells were used for the 24 h IRAK4 degradation assay.

Cells were seeded in six-well plates at 6 × 10^5^ cells per well in 2 mL medium and incubated overnight at 37 °C, 5% CO_2_. Plasmid DNA (2 μg in 200 μL phenol red-free Opti-MEM per well) was mixed with linear polyethyleneimine (PEI; Polysciences, 23966-1) at a final concentration of 1 mg/mL (6 μL per well), vortexed briefly, centrifuged and incubated at room temperature for 15-20 min before being applied dropwise to the cells. Transfected cells were maintained for at least 24 h before further experimentation.

### Studies in animals

All animal experiments were conducted in accordance with the guidelines approved by the Committee on the Ethics of Animal Experiments (ethical approval numbers: E-MBPK-2024-12-14 for pharmacokinetic studies; E-MBSC-2025-1-5 and E-MBSC-2025-3-7 for efficacy studies). Xenograft efficacy experiments were additionally approved by GemPharmatech Co., Ltd. Male ICR mice (4-6 weeks old) were used for pharmacokinetic studies and 5-week-old male BALB/c nude mice for xenograft studies; all animals were housed under standard specific pathogen-free conditions.

### HTRF CRBN competitive binding assay

CRBN binding affinity was determined using an HTRF-based competitive binding assay kit (PerkinElmer, 64BDCRBNPEG). Compounds were serially diluted in DMSO and transferred into white low-volume 96-well plates (Cisbio, 66PL96025). Recombinant GST-tagged human CRBN protein was added, followed by HTRF detection reagents including europium cryptate-labelled anti-GST antibody and XL665-labelled thalidomide tracer. After incubation for 3 h at room temperature, fluorescence signals were measured using an EnVision plate reader. IC_50_ values were calculated by nonlinear regression using a four-parameter dose-response model in GraphPad Prism.

### NanoBRET cellular CRBN binding assay

Mammalian expression vectors encoding NanoLuc-CRBN^WT^ and DDB1 were purchased from Promega. NanoLuc-CRBN^H353A^ constructs were synthesized by GenScript. Cells were co-transfected with NanoLuc-CRBN and DDB1 expression plasmids at a 1:9 ratio as described under “Reagents, cell lines and antibodies”. After 18-20 h, cells were collected and resuspended in phenol red-free Opti-MEM supplemented with 4% FBS. Cell density was adjusted to 3 × 10^5^ cells/mL, followed by addition of HaloTag 618 Ligand (Promega). Cells treated with DMSO in the absence of HaloTag 618 Ligand were used for background correction. Cells were dispensed into white 384-well plates (Corning, 3570) at 25 μL per well. Compounds were added in an eight-point serial dilution starting from 10 μmol/L and plates were incubated for 3 h at 37 °C. NanoBRET NanoGlo substrate (Promega) was then added according to the manufacturer’s instructions. BRET signals were calculated as the ratio of acceptor-channel to donor-channel luminescence. Background signals from wells lacking HaloTag 618 Ligand were subtracted, data were normalized to DMSO-treated controls containing HaloTag 618 Ligand and scaled to a 0-1 range for curve fitting, and IC_50_ values were calculated by nonlinear regression in GraphPad Prism.

### Chemical stability assay

Stock solutions of all compounds were prepared at 40 mmol/L in DMSO. Compounds were diluted to 400 μmol/L in 500 μL of VCaP cell culture medium or PBS and incubated at 37 °C. At 0, 1, 3, 6 and 24 h, 50 μL aliquots were collected and mixed with 100 μL of acetonitrile. Samples were centrifuged at 12,000 rpm for 20 min and the supernatants were analyzed by UPLC using a gradient of water and acetonitrile or water and methanol, depending on the compound. The area under the curve of the UV peak corresponding to the parent compound was determined for each time point. The percentage of compound remaining relative to the initial amount was plotted against time and half-lives were calculated using a one-phase exponential decay model in GraphPad Prism.

### Kinetic solubility (titration method)

Test compound (3-10 mg) was weighed and dissolved in DMSO to form a 50 mg/mL stock solution. The stock solution was added dropwise with vortexing to a 1.5 mL brown tube containing 1 mL of deionized water until the compound precipitated. After centrifugation at 3000 rpm for 15 min, the supernatant was filtered through a 0.45 μm membrane. The initial filtrate was discarded and the subsequent filtrate was diluted one-fold with methanol and injected into HPLC. The peak area was measured and kinetic solubility was calculated according to the established equation: Area = a × Conc (μg/mL) + b.

### Cell viability assay

Cells were seeded in 96-well plates at 5000 cells per well and allowed to attach overnight before compound treatment. Cells were treated with serial dilutions of compounds for 72 h. Cell viability was measured using CellTiter-Glo reagent according to the manufacturer’s instructions and luminescence was recorded on a Tecan microplate reader. Dose-response curves and IC_50_ values were analyzed using GraphPad Prism.

### Western blotting and protein degradation quantification

Cells or tumor tissues were lysed in RIPA buffer (Applygen, C1053) supplemented with protease inhibitor cocktail. Lysates were sonicated and centrifuged to remove insoluble debris, followed by addition of 5× SDS loading buffer (Applygen, B1012) and denaturation at 95 °C for 10 min. Proteins were separated by SDS-PAGE using 8% polyacrylamide gels and transferred onto PVDF membranes (Millipore, IPVH00010) activated with ethanol. Membranes were blocked in 5% non-fat milk in TBST (Servicebio, G2150) for 1 h at room temperature and incubated overnight at 4 °C with primary antibodies. After washing, membranes were incubated with HRP-conjugated secondary antibodies (1:5000) for 1 h at room temperature. Protein bands were visualized using SuperSignal West Pico PLUS substrate (Thermo Fisher Scientific, 34580) and imaged on a Tanon-5200 chemiluminescence imaging system. Band intensities were quantified using ImageJ.

### siRNA-mediated CRBN knockdown

VCaP cells were seeded in six-well plates to 30-50% confluence and transfected with CRBN-targeting siRNAs using Lipofectamine RNAiMAX (Thermo Fisher Scientific) according to the manufacturer’s protocol. Knockdown efficiency was confirmed by Western blotting 48 h after transfection, followed by treatment with DMSO or SWC-34 (1 μmol/L) for 4 h before downstream analysis.

### Quantitative proteomics

Sample preparation: cells were treated under the conditions specified in Supplementary Table 2. Following treatment, cells were lysed in buffer containing 8 mol/L urea, 50 mmol/L Tris-HCl (*p*H 8.0) and 10 mmol/L dithiothreitol. Lysates were clarified by centrifugation at 13,000 × g for 10 min at 4 °C and protein concentrations were determined using the Bradford assay. For each sample, 50 μg protein was reduced, alkylated and digested overnight at 37 °C with trypsin (Promega, V5111) at a 1:50 enzyme-to-protein ratio (w/w). Peptides were acidified to pH 2-3 with formic acid and desalted using C18 solid-phase extraction plates (Waters, WAT020805). Desalted peptides were dried under vacuum and stored at -80 °C until LC-MS/MS analysis. For the SWC-34 comparison, VCaP cells received vehicle or 1 μmol/L SWC-34 for 4 h, with three biological replicates per condition.

LC-MS/MS analysis: desalted peptides were reconstituted in 1% formic acid and separated on a PepMap Neo C18 column (2 μm, 75 μm × 150 mm; Thermo Fisher Scientific) using a Vanquish Neo UHPLC system coupled online to an Orbitrap Exploris 480 mass spectrometer (Thermo Fisher Scientific). Peptides were eluted over a 65-min linear gradient of 4%-100% acetonitrile containing 0.1% formic acid at 300 nL/min. Data were acquired in data-independent acquisition (DIA) mode. Full MS scans were acquired over m/z 375-1500 at a resolution of 60,000 with an AGC target of 300% and automatic maximum injection time. DIA MS/MS scans were acquired using variable isolation windows spanning m/z 200-1500 at a resolution of 15,000, with normalized collision energy of 30%, AGC target of 75% and maximum injection time of 22 ms. Only precursor ions with charge states 2-6 were included.

Data analysis: raw MS files were processed using DIA-NN for peptide and protein identification with the false discovery rate controlled at 1% at both precursor and protein levels. Protein inference and quantification were performed against the UniProt human reference proteome database. Protein quantification intensity tables were analyzed and visualized using the BioLadder platform without missing-value imputation.

### Co-immunoprecipitation assay

CRBN mutant plasmids (E377A, F102A, F150A and H353A) were synthesized by GenScript based on CRBN wild-type plasmids. For GSPT1-CRBN ternary complex formation, cells were transiently co-transfected with plasmids encoding HA-GSPT1 and CRBN wild type or the indicated mutants. After 48 h, cells were harvested and lysed in IP lysis buffer. Lysates were clarified by centrifugation at maximum speed for 15 min at 4 °C. Supernatants were treated with DMSO or SWC-34 (0.1 μmol/L) for 4 h, then incubated with HA magnetic beads (MCE) overnight at 4 °C with gentle rotation. Beads were washed five times with IP lysis buffer. Bound proteins were eluted by boiling in 5× SDS-PAGE loading buffer, separated by SDS-PAGE and analyzed by Western blotting using the indicated antibodies. Band intensities were quantified using ImageJ, normalized to immunoprecipitated CRBN levels and expressed relative to the corresponding DMSO-treated control for each mutant, with the control set to 1.

### Protein expression and purification

N-terminal GFP-6×His-3C- and C-terminal FLAG-TEV-tagged human CRBN (residues 1-442) and human DDB1^ΔBPB^ (residues 1-395 and 706-1140 connected by a GNGNSG linker) were co-expressed in Sf9 insect cells using the Bac-to-Bac baculovirus system. Cell pellets were lysed in buffer containing 50 mmol/L Tris-HCl pH 7.5, 500 mmol/L NaCl, 10 mmol/L imidazole, 15% glycerol, 2 mmol/L TCEP and protease inhibitors. Clarified lysates were subjected to Ni-NTA affinity chromatography, followed by 3C protease cleavage, ANX anion exchange chromatography and size-exclusion chromatography in 10 mmol/L HEPES *p*H 7.0, 300 mmol/L NaCl and 3 mmol/L TCEP.

GSPT1 domains 2-3 (residues 437-633) were expressed as an MBP fusion in Escherichia coli BL21(DE3) Star cells. Expression was induced at OD600 ≈ 0.6 for 20 h at 16 °C. Protein was purified by amylose affinity chromatography followed by 3C protease cleavage, ANX anion exchange chromatography and size-exclusion chromatography in the same buffer.

BRD4 bromodomain 1 (BD1, residues S42-E170) and the CRBN thalidomide-binding domain (TBD, residues C318-I442) were expressed in E. coli BL21(DE3) using pET-28b(+) vectors with N-terminal His tags. Expression was induced with 0.2 mmol/L IPTG at OD600 ≈ 0.5 for 16 h at 18 °C. Cells were lysed in phosphate buffer (10 mmol/L Na_2_HPO_4_, 2 mmol/L NaH_2_PO_4_, 135 mmol/L NaCl, 4.7 mmol/L KCl, 10% glycerol, *p*H 7.4) containing 1 mmol/L PMSF, clarified by centrifugation and purified by Ni-NTA affinity chromatography. His-BD1 was desalted and concentrated. His-MBP-CRBN was cleaved with His-tagged TEV protease at 4 °C overnight and the cleaved CRBN was separated from tags and uncleaved protein by a second Ni-NTA purification. All purified proteins were concentrated, flash-frozen and stored at -80 °C.

### Cryo-EM sample preparation

Frozen CRBN-DDB1^ΔBPB^ complexes (5 mg/mL) were thawed and diluted to 5.4 μmol/L in 10 mmol/L HEPES *p*H 7.0, 300 mmol/L NaCl, 3 mmol/L TCEP. The complex (5.4 μmol/L) was incubated with 134 μmol/L SWC-34 and 27 μmol/L GSPT1 at 4 °C for 30-60 min. Aliquots (3 μL) were applied to glow-discharged 300-mesh Quantifoil R 1.2/1.3 grids, blotted for 10 s and plunge-frozen in liquid ethane using an FEI Mark IV Vitrobot operated at 4 °C and 100% humidity.

### Cryo-EM data acquisition, processing and model building

Data were collected on a Thermo Fisher Titan Krios transmission electron microscope operating at 300 keV with a Falcon 4i direct electron detector at a magnification of 165,000 ×, corresponding to a pixel size of 0.729 Å. A total of 15,204 movies were collected with 40 frames per movie over a total dose of 50 e-/Å^2^ with a defocus range of 0.8-1.8 μm. Frames were processed in RELION 4.0. Whole-frame motion was corrected and contrast transfer function parameters estimated; images with CTF fits to 3.5 Å or better were selected. Particles were picked using automated template picking and used in reference-free two-dimensional and three-dimensional classification. Particles contributing to poor classes were removed, and the remainder were subjected to Bayesian polishing, CTF refinement and three-dimensional auto-refinement, followed by a further round of three-dimensional classification and refinement to yield the final maps. Local resolution was determined in RELION using half-reconstructions as input maps.

Model building and refinement were initiated with published models for CRBN, DDB1 and GSPT1 (PDB: 5HXB, 6XK9)^33,34^. Iterative rounds of model building and refinement were performed in PHENIX v1.16 and Coot 0.9.8.1 until reasonable agreement between model and data was achieved. Composite maps of focused local refinements were used to improve the model where appropriate, but validation was performed on non-composite maps. UCSF Chimera was used to interpret the reconstructions and atomic models and to generate figures. Quality of model fitting to the map was evaluated from per-residue correlation coefficients output by PHENIX. Data collection, refinement and validation statistics are given in Supplementary Table 3.

### Structural superposition and interface analysis

Structural superpositions were performed in UCSF ChimeraX v1.10. Published CRBN structures were aligned by RMSD-minimized backbone superposition of the CRBN C-terminal domain. Apo CRBN (PDB: 8CVP)^27^ and IMiD-bound CRBN complexes (PDB: 4TZ4, 8D81, 8OIZ, 8OJH, 9FJX)^12,27–29^ were compared to assess sensor-loop rearrangement on ligand binding. The SWC-34-induced ternary complex was compared with the CC-885- and CC-90009-induced GSPT1 complexes (PDB: 5HXB, 6XK9)^33,34^ and with the set of reported closed-state CRBN ternary assemblies listed under Data availability. Interface contacts were analyzed and figures prepared in ChimeraX.

### Molecular docking

Docking of dBET-41 and dBET-51 into the BRD4-CRBN complex was performed using Watvina. The crystal structure of BRD4 BD1 (PDB: 6BOY)^39^ served as the receptor template. The JQ1 moiety of each PROTAC was used as a pharmacophore to define the binding pocket for structure-based docking. Ligand and protein structures were prepared by adding hydrogens, assigning charges and optimizing geometries in ChimeraX v1.10. Docked poses were ranked by scoring function and representative conformations were visualized in Mol* to analyse ligand orientation and key interactions at the BRD4-CRBN interface.

### SPR binding kinetics assay

SPR measurements were conducted on a Biacore T200 instrument (GE Healthcare) at 25 °C. Recombinant human CRBNCTD was immobilized onto a CM5 sensor chip by amine coupling in 1× PBS-P buffer, reaching a density of approximately 12,000 response units. Compounds were prepared in running buffer (1× PBS-P supplemented with 0.5% DMSO) and serially diluted twofold from a top concentration of 6.2 μmol/L. Single-cycle kinetics experiments were performed with a contact time of 60 s, a dissociation time of 60 s and a flow rate of 30 μL/min. Data were processed and fitted using Biacore T200 Evaluation Software.

### HTRF ternary complex cooperativity and formation assays

HTRF assays were performed at room temperature in a final volume of 20 μL per reaction. Lenalidomide-Cy5 was used as a fluorescent tracer for CRBN. For binary binding to CRBN, 20 nmol/L terbium-labelled CRBN_CTD_ (CRBN_CTD_-Tb) was incubated with serially diluted PROTACs for 1 h, followed by addition of 80 nmol/L lenalidomide-Cy5 and a further 1 h incubation. For ternary complex cooperativity, 20 nmol/L CRBN_CTD_-Tb, 1000 nmol/L His-BD1 and serially diluted PROTACs were incubated for 1 h, followed by 80 nmol/L lenalidomide-Cy5 for 1 h. For direct detection of ternary complex formation, 10 nmol/L anti-His-Tb, 20 nmol/L His-BD1, 1000 nmol/L CRBN_CTD_-Cy5 and serially diluted PROTACs were incubated for 1 h. Reaction mixtures were transferred to a 384-well microplate and time-gated emission signals at 552 nm (Tb) and 665 nm (Cy5) were measured on a TECAN Spark microplate reader. Signals were background-subtracted and normalized to DMSO controls, and data were fitted in GraphPad Prism. The cooperativity factor was calculated as α = K_d_,binary / K_d_,ternary.

### Fluorescent protein labelling and photophysical characterization

CRBN and anti-His proteins were labelled separately with Tb or Cy5 by NHS ester chemistry. Proteins were buffer-exchanged into 100 mmol/L NaHCO_3_ (*p*H 9.0) and reacted with a molar excess of the respective dye overnight at 4 °C. Conjugates were purified by repeated desalting (7 kDa MWCO) to remove unreacted dye. Protein and dye concentrations were determined spectrophotometrically to calculate labelling ratios. Absorption and emission spectra were recorded in PBS (*p*H 7.4).

### Pharmacokinetic study in mice

Male ICR mice (4-6 weeks old) received the indicated compounds by intravenous administration (2 mg/kg) or oral gavage (10, 20 or 30 mg/kg). Compounds were formulated in a vehicle containing 10% DMSO, 5% Tween 80 and 85% saline supplemented with 10% SBE-β-CD. At designated time points, blood samples were collected into sodium heparin-coated tubes, maintained on wet ice and centrifuged at 6,000 rpm for 3 min to isolate plasma. Plasma concentrations were quantified by LC-MS/MS. Pharmacokinetic parameters were calculated using Phoenix WinNonlin.

### VCaP xenograft efficacy studies

To establish the castration-resistant prostate cancer xenograft model, VCaP cells (1 × 10^7^) mixed with Matrigel (Corning Life Sciences) at a 1:1 ratio were injected subcutaneously into the right flank of each mouse. Tumors were allowed to grow until the mean volume reached approximately 100 mm³, at which point castration surgery was performed. One week after surgery, mice were randomly assigned to treatment groups and administered vehicle, SWC-34, enzalutamide, dAR-10 or ARV-110 by once-daily oral gavage for 24 days. Tumor size was measured twice weekly with calipers and tumor volume calculated as length × width² × 0.5. Body weights were recorded daily. Tumor growth inhibition (TGI) was calculated as TGI (%) = [1 - (ΔT/ΔC)] × 100%, where ΔT and ΔC are the changes in mean tumor volume in the treatment and control groups from treatment initiation to termination. At the endpoint, mice were euthanized and tumors and major organs were harvested and weighed. Tissues were fixed in 4% paraformaldehyde, embedded in paraffin, sectioned at 4 μm and stained with haematoxylin and eosin for histological analysis.

### Statistical analysis

Statistical analyses were performed using GraphPad Prism unless otherwise indicated. Data are presented as mean ± SEM (n ≥ 3) unless otherwise specified. For comparisons involving a single independent variable, statistical significance was determined by one-way ANOVA followed by Sidak’s multiple-comparison test versus the corresponding vehicle group. For experiments involving two independent variables, significance was determined by two-way ANOVA followed by Dunnett’s multiple-comparison test. P values are defined as *P < 0.05, **P < 0.01, ***P < 0.001, ****P < 0.0001; ns, not significant (P ≥ 0.05).

## Data availability

Cryo-EM density maps and atomic coordinates generated in this study have been deposited in the Electron Microscopy Data Bank (EMDB) and Protein Data Bank (PDB) under the following accession numbers: DDB1ΔBPB-CRBN-SWC-34-GSPT1 ternary complex global reconstruction (EMD-67825), local focused reconstruction of the CRBN-SWC-34-GSPT1 interface (EMD-67823), composite map (EMD-67279) and atomic model (PDB: 9XUX).

Additional structural data used in this study were obtained from the Protein Data Bank under accession codes: apo CRBN (8CVP); IMiD-bound CRBN complexes (4TZ4, 8D81, 8OIZ, 8OJH, 9FJX); CRBN ternary complexes with GSPT1 (5HXB, 6XK9, 9HNE), IKZF1 (9Y7D, 8D80, 8D7Z, 9OUK, 9Q2D), IKZF2 (7LPS, 8DEY, 9E2U, 9Q22), CK1α (5FQD, 8G66), SALL4 (6UML, 8U15, 8U16, 8U17), ZNF692 (6H0G), WIZ (8TZX), SD40 (8TNQ, 8TNP, 8TNR), PPIL4 (9DWV), PDE6D (9DWW), mTOR (9NGT), G3BP2 (9OS2), VAV1 (9NFR) and NEK7 (9NFQ); and BRD4 ternary complexes (9SAF, 9SAI, 6BOY).

The source data for Fig. 2D accompany Supplementary Table 2. The Excel workbook contains protein accessions, gene names, abundance ratios and P values for all 7,925 proteins quantified in the SWC-34 experiment. Supplementary Table 3 reports the cryo-EM data collection, refinement and validation statistics.

## Acknowledgments

This work was supported by the National Major Scientific and Technological Special Project for Innovative Drug Development (Grant No. 2026ZD1806900, Project 3, China), the Shandong Provincial Natural Science Foundation Joint Fund for Innovation and Development (Grant No. ZR2025LSW005, China), the Natural Science Foundation of Shandong Province Youth Program (Grant No. ZR2023QB009, China), the Qingdao Science and Technology Demonstration Project under the Qingdao Municipal Science and Technology Bureau (Grant No. 25-1-1-sfgc-2-gx, China), and the State Key Laboratory of Natural and Biomimetic Drugs (Grant No. KF2025023, China). Pharmacokinetic and in vivo pharmacology studies were performed with substantial assistance from Xiyu Wang, Kun Xu, Jun Sun, Xuemei Song, Ning Zhang, and Kaikai Zhang at Qingdao Prociva Therapeutics Biomedical Technology Co., Ltd. Molecular graphics and structural analyses were performed using UCSF ChimeraX. We thank Dr. Ximing Xu and colleagues for providing the Watvina docking software and guidance on pharmacophore-based docking protocols.

## Author contributions

Chong Qin and Xiao Wang conceptualized the study. Xiao Wang designed the ligands, IDG-based molecular glue degraders and IDG-based PROTACs, planned synthetic routes and guided resolution of synthetic challenges, coordinated the overall research strategy and execution, performed structural biology analyses and molecular docking, guided cryo-EM atomic model building, and prepared the figures and manuscript with input from all authors. Ling Ge designed and performed the biological evaluation studies, conducted protein purification experiments, and analysed biological data with assistance from Miaoyuan Yang, Zongqun Zhang and Sai Zhang. Shanwen Yuan and Wei Zhan synthesized and characterized the CRBN ligands B4, B5, B6, H4 and H5, designed and synthesized the SWC-series molecular glues, synthesized the positive-control PROTACs dBET-1, KT-474 and IDG-based BET and IRAK4 degraders, and contributed to construction of the in-house molecular glue degrader library. Tengjiang Zhong, Xuan Chen, Qi He, Chengwei Zhang and Zhaojuan Liu synthesized, purified and characterized the CRBN ligand screening compounds A4-A6 and C4-F6, synthesized IDG-based PROTACs, and contributed to construction of the in-house molecular glue degrader library. Huan Liu and Anran Zhang established and performed the HTRF-based binary and ternary binding assays for PROTAC characterization under the supervision of Xue Qiu. Sai Zhang performed the pharmacokinetic studies and in vivo efficacy experiments. Miaoyuan Yang and Zongqun Zhang performed CRBN ligand affinity assays and degradation evaluation studies. Xiaohui Zhang performed and supervised the proteomics experiments and data analysis. Wanqiu Wang and Ran Ma performed protein purification, cryo-EM sample preparation, data collection and processing, three-dimensional reconstruction and atomic model building. Zhuoyue Li supervised the design and implementation of the biological evaluation systems. Xue Qiu supervised the HTRF-based PROTAC binding studies. Chong Qin supervised the overall study and manuscript preparation. Xiao Wang and Chong Qin wrote the original manuscript. All authors edited and approved the final article.

