## Supplementary Information for "Indolyl glutarimides as alternative cereblon recruiters for molecular glue and PROTAC degraders"

[#]These authors contributed equally.

*To whom correspondence should be addressed: Zhuoyue Li: lzy@ouc.edu.cn; Xue Qiu: qiuxue@ouc.edu.cn; Chong Qin: qc@ouc.edu.cn

### Supplementary Table 1. Plasmids, siRNA and antibodies.

#### a. Plasmids and siRNA

| Name | Source |
| --- | --- |
| Nanoluc-CRBNWT | NanoLuc®-CRBN Fusion Vector was obtained from Promega |
| Nanoluc-CRBNH353A | The coding sequence of CRBN H353A mutation was subcloned into the NanoLuc®-CRBN Fusion Vector by GenScript. |
| Nanoluc-CRBNF102A | The coding sequence of CRBN F102A mutation was subcloned into the NanoLuc®-CRBN Fusion Vector by GenScript. |
| Nanoluc-CRBNF150A | The coding sequence of CRBN F150A mutation was subcloned into the NanoLuc®-CRBN Fusion Vector by GenScript. |
| Nanoluc-CRBNE377A | The coding sequence of CRBN E377A mutation was subcloned into the NanoLuc®-CRBN Fusion Vector by GenScript. |
| HA-GSPT1 | The coding sequence of GSPT1 was subcloned into the pCDNA3.1-HA-C by MiaoLingBio |
| GFP-6his-3C-CRBN(1-442)-tev-Flag | The coding sequence was subcloned into the pFastbac 1 |
| DDB1ΔBPB | The coding sequence was subcloned into the pFastbac 1 |
| pMAL-MBP-3C-GSPT1 (437–633) | The coding sequence was subcloned into the pET-28b(+) vector |
| CRBN-CTD | C-terminal thalidomide-binding domain of human CRBN (CTD, residues C318–I442) with an N-terminal MBP tag were sub-cloned into a pET-28b(+) vector |
| His-BD1 | The DNA sequence encoding human BRD4 bromodomain 1 (BD1, residues S42–E170) was subcloned into the pET-28b(+) vector |
| Flag-CRBN | The Flag-tagged CRBN expression plasmid was purchased from Sino Biological |
| si-CRBN | 5’-AAGUGUCUCAUGCACAUAUCCAUGA-3’ |

#### b. Primary antibodies

| Name | Supplier | Cat. No. | Antibody dilution ratio |
| --- | --- | --- | --- |
| Rabbit anti-BRD4 Antibody | Bethyl Laboratories | A301-985A100 | 1:1000 |
| Rabbit Recombinant Monoclonal Androgen Receptor antibody - conjugated to HRP | Abcam | ab194196 | 1:8000 |
| GAPDH (14C10) Rabbit Monoclonal Antibody (HRP Conjugate) | Cell Signaling Technology | #3683 | 1:3000 |
| α-tubulin Recombinant Mouse mAb (HRP Conjugate) | Starter Biotechnology | S0B0800 | 1:5000 |
| Anti-eRF3/GSPT1 antibody [EPR22908-103] | Abcam | ab234433 | 1:5000 |
| Anti-HiBiT Monoclonal Antibody | Promega | N7200 | 1:5000 |
| Btk (C82B8) Rabbit Monoclonal Antibody | Cell Signaling Technology | #3533 | 1:1000 |
| IRAK4 Antibody | Cell Signaling Technology | #4363 | 1:1000 |
| HRP Anti-beta Actin antibody | Abcam | ab49900 | 1:3000 |

| Name | Supplier | Cat. No. | Antibody dilution ratio |
| --- | --- | --- | --- |
| Ikaros Antibody | Cell Signaling Technology | #5443 | 1:1000 |
| ARID2 (D8D8U) Rabbit Monoclonal Antibody | Cell Signaling Technology | #82342 | 1:1000 |
| Anti-Sall4 antibody | Abcam | ab29112 | 1:1000 |
| CRBN (D8H3S) Rabbit Monoclonal Antibody | Cell Signaling Technology | #71810 | 1:1000 |
| Androgen Receptor Antibody | Santa Cruz Biotechnology | sc-7305 | 1:500 |
| HA Tag antibody | Proteintech | HRP-81290 | 1:3000 |
| Ubiquitin antibody | Santa Cruz Biotechnology | sc-8017 | 1:1000 |
| Ubiquitin Rabbit pAb | ZEN-BIOSCIENCE | 382766 | 1:1000 |
| Goat anti-Rabbit IgG with HRP | Jackson ImmunoResearch | 111-035-003 | 1:10000 |
| Goat anti-Mouse IgG with HRP | Jackson ImmunoResearch | 115-035-003 | 1:10000 |

#### Supplementary Table 2. Quantitative proteomics of SWC-34-treated VCaP cells.

VCaP cells were treated with 1 μmol/L SWC-34 for 4 h. Of the 7,925 quantified proteins, GSPT1 and GSPT2 met both criteria for downregulation ($\log_2$ fold change $\leq -1$ and $P \leq 0.01$). The table shows the two proteins highlighted in Fig. 2D.

| Gene | Protein accession | SWC-34/DMSO ratio | *P* value |
| --- | --- | --- | --- |
| GSPT1 | P15170 | 0.1594 | 0.000873 |
| GSPT2 | Q8IYD1 | 0.1118 | 0.001181 |

The accompanying workbook (Supplementary_Table_2.xlsx) contains the protein accessions, abundance ratios, *P* values and gene names for the full dataset.

#### Supplementary Table 3. Cryo-EM data collection, refinement and validation.

| Parameter | Value |
| --- | --- |
| Microscope / detector | Titan Krios / Falcon 4i |
| Accelerating voltage / nominal magnification | 300 kV / 165,000× |
| Pixel size / defocus range | 0.729 Å / 0.8–1.8 μm |
| Total exposure / frames per movie | 50 electrons/$Å^2$ / 40 |
| Movies collected / micrographs retained | 15,204 / 12,851 |
| Particles after 2D classification | 1,395,926 |
| Particles used, EMDB global / focused entries | 140,702 / 140,702 |
| Reconstruction / model building and refinement | RELION 4.0 and cryoSPARC / Coot 0.9.8.1 and PHENIX 1.16 |
| Global / focused maps | EMD-67825 / EMD-67823 |
| Mask-corrected half-map FSC = 0.143 (global / focused) | 2.64 Å / 3.16 Å |
| Unmasked half-map FSC = 0.143 (global / focused) | 3.39 Å / 4.07 Å |
| Composite map / fitted atomic model | EMD-67279 / PDB 9XUX |
| Modeled protein residues (DDB1 / CRBN / GSPT1) | 784 / 339 / 192 (1,315 total) |
| Non-hydrogen atoms / modeled ligand and ion | 9,699 / one SWC-34 (A1E15) and one $Zn^{2+}$ |
| Protein bond-length / bond-angle RMS Z-scores | 0.27 / 0.41 |
| All-atom clashscore | 9 |
| Ramachandran favored / allowed / outliers | 1,260 / 25 / 2 of 1,287 (97.90% / 1.94% / 0.16%) |
| Rotamer outliers | 3 of 951 (0.32%) |
| Mean Q-score / atom inclusion (composite map) | 0.490 / 0.994 at contour level 0.000219 (atom inclusion) |

FSC, Fourier shell correlation. Mask-corrected estimates come from the deposited author curves. Unmasked estimates were calculated by wwPDB from the global and focused half-maps. Geometry and map–model statistics refer to the deposited coordinates and composite map. Protein geometry RMS Z-scores are dimensionless. Sources: EMDB EMD-67825 and EMD-67823 (validation reports, section 4.2) and the wwPDB validation report for 9XUX/EMD-67279 (sections 2, 5 and 9).

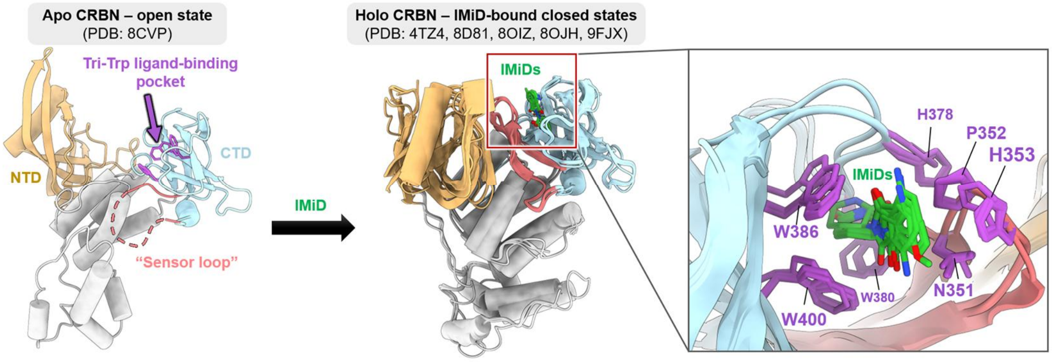

**Supplementary Figure 1.** Structural superposition of apo CRBN (PDB: 8CVP) and IMiD-bound CRBN complexes (PDBs: 4TZ4, 8D81, 8OIZ, 8OJH, 9FJX) reveals pronounced conformational rearrangement of the sensor loop upon ligand binding. Close-up view highlights conserved IMiD positioning within the tri-Trp pocket and the spatial arrangement of sensor loop residues surrounding the ligand core.

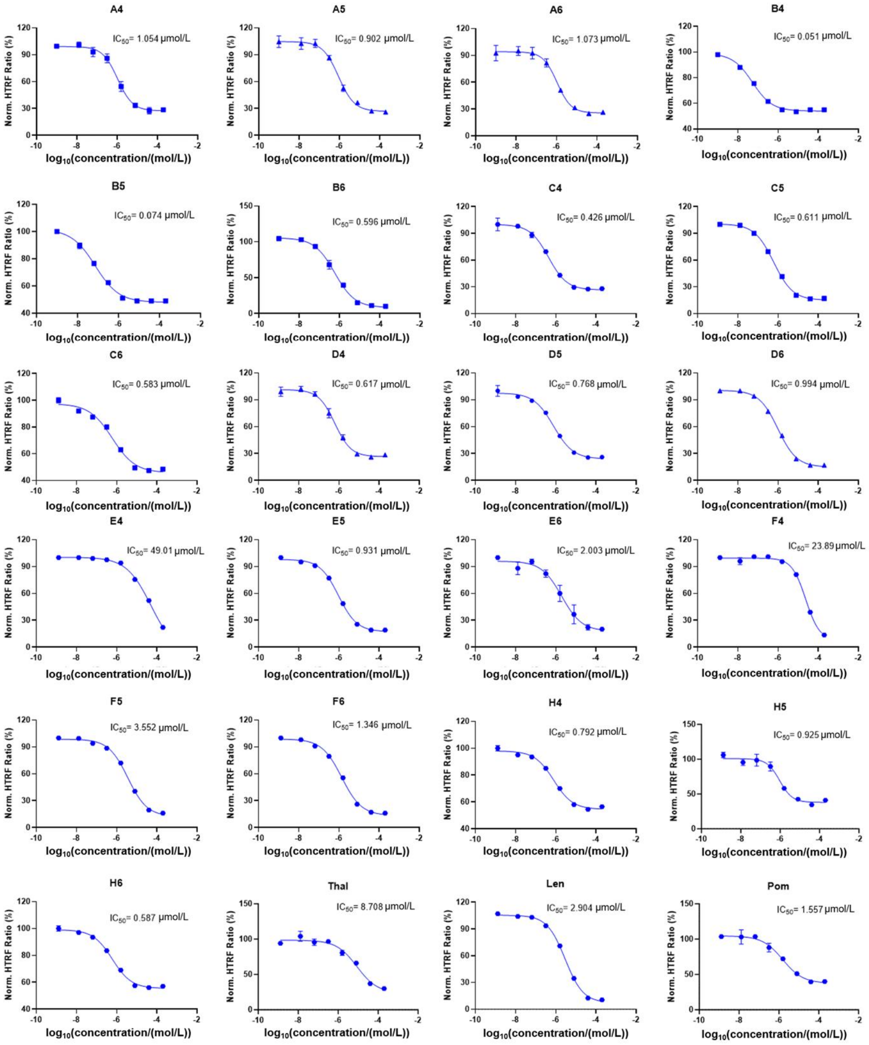

**Supplementary Figure 2.** HTRF assays evaluating the binding affinity of compounds to CRBN. Data are presented as the mean of two independent biological experiments.

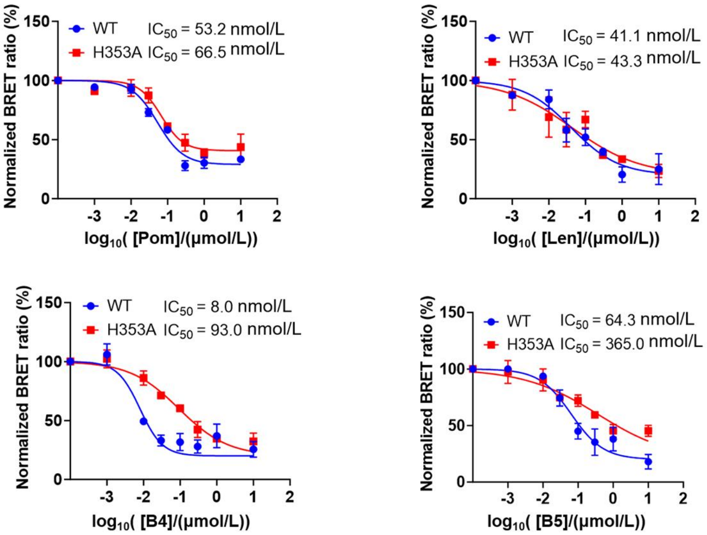

**Supplementary Figure 3.** NanoBRET binding curves of compounds to $CRBN^{WT(-/-)}$ or $CRBN^{H353A(-/-)}$ in HEK293T cells measured by competition with Thalidomide-Red. BRET signals were normalized to DMSO. Curves represent best fit of means from two (Len, lenalidomide) or three (Pom, pomalidomide; B4; B5) biologically independent experiments ± range (Len) or ± SEM (Pom, B4, B5).

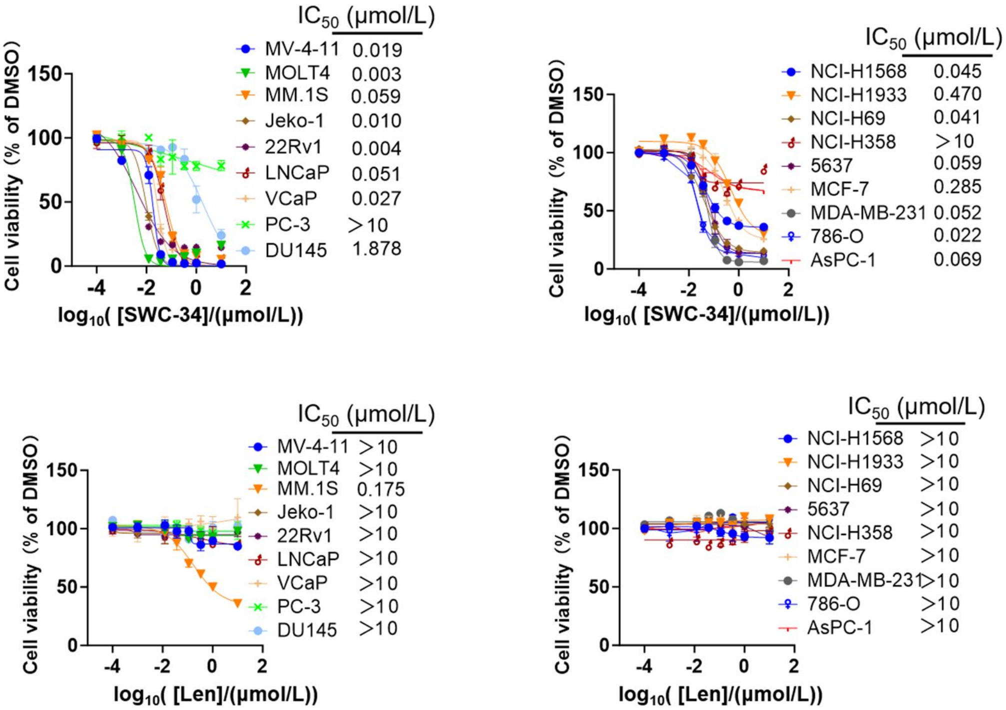

**Supplementary Figure 4.** Dose–response curves of SWC-34 and lenalidomide (Len) across a panel of 18 cancer cell lines following 72 h treatment. Cell viability was measured by CTG assay. Data are mean ± SEM from three biologically independent experiments.

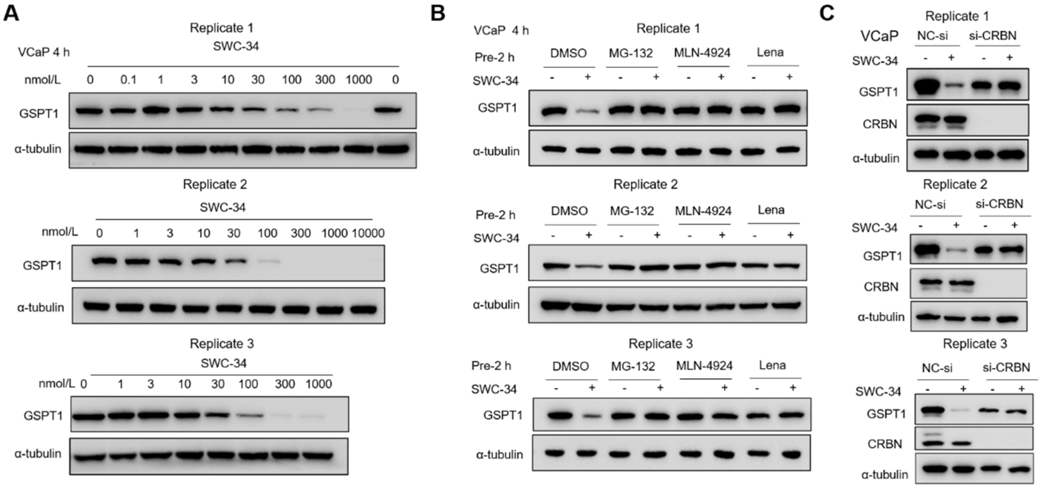

**Supplementary Figure 5.** Western blot analysis of SWC-34-mediated GSPT1 degradation in VCaP cells. (A) Dose-dependent GSPT1 degradation in VCaP cells treated with SWC-34 (0–10 μmol/L) for 4 h. (B) Pre-treatment with MG132 (3 μmol/L), MLN4924 (0.5 μmol/L), or lenalidomide (10 μmol/L) for 2 h blocked SWC-34-induced GSPT1 degradation in VCaP cells. (C) Knockdown of CRBN using siRNAs (si-CRBN) prevented SWC-34-mediated GSPT1 degradation compared to non-targeting controls (NC-si) in VCaP cells.

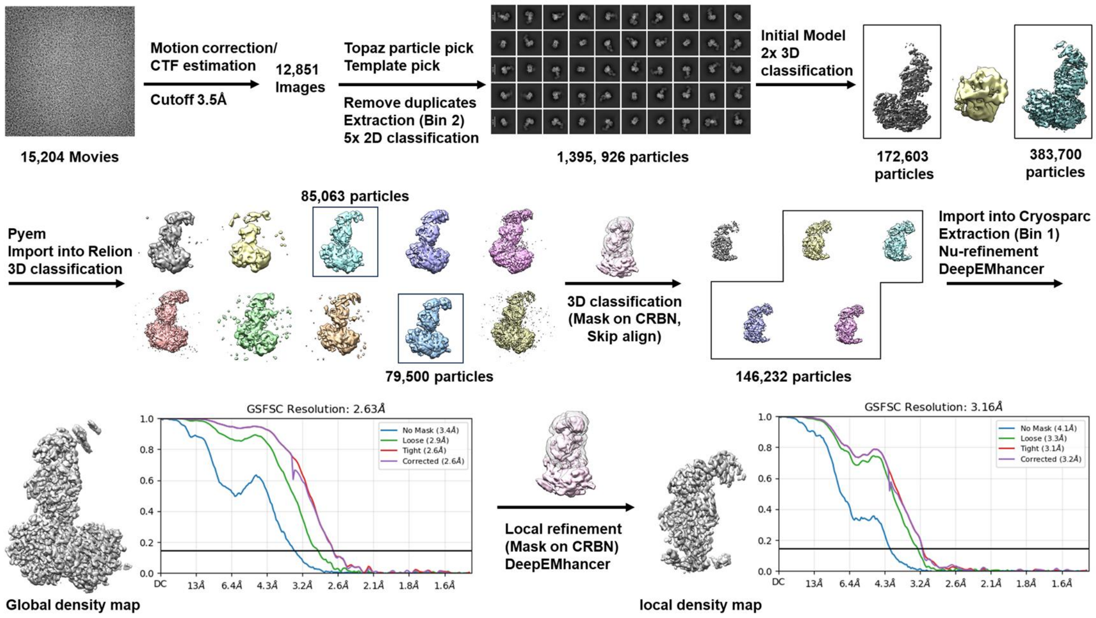

**Supplementary Figure 6.** Cryo-EM data processing workflow for reconstruction of the global and local maps of the $DDB1^{\Delta BPB}$–CRBN–SWC-34–GSPT1 ternary complex.

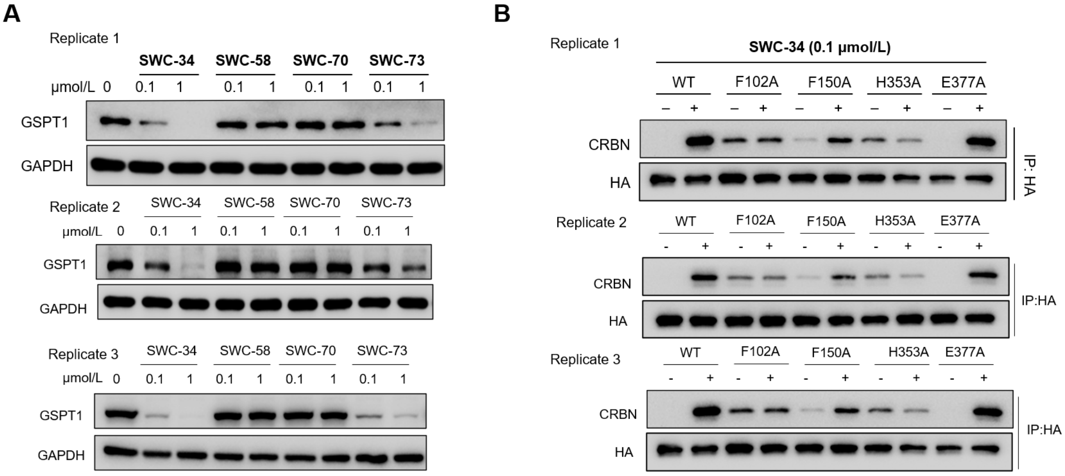

**Supplementary Figure 7.** (A) Comparison of SWC-34 and its analogues (SWC-58, SWC-70, SWC-73) in inducing GSPT1 degradation in VCaP cells at 0.1 or 1 μmol/L for 6 h. (B) HA immunoprecipitation followed by Western blot in CRBN-knockout HEK293T cells transiently transfected with indicated CRBN variants and HA-GSPT1, treated with DMSO or SWC-34 (0.1 μmol/L).

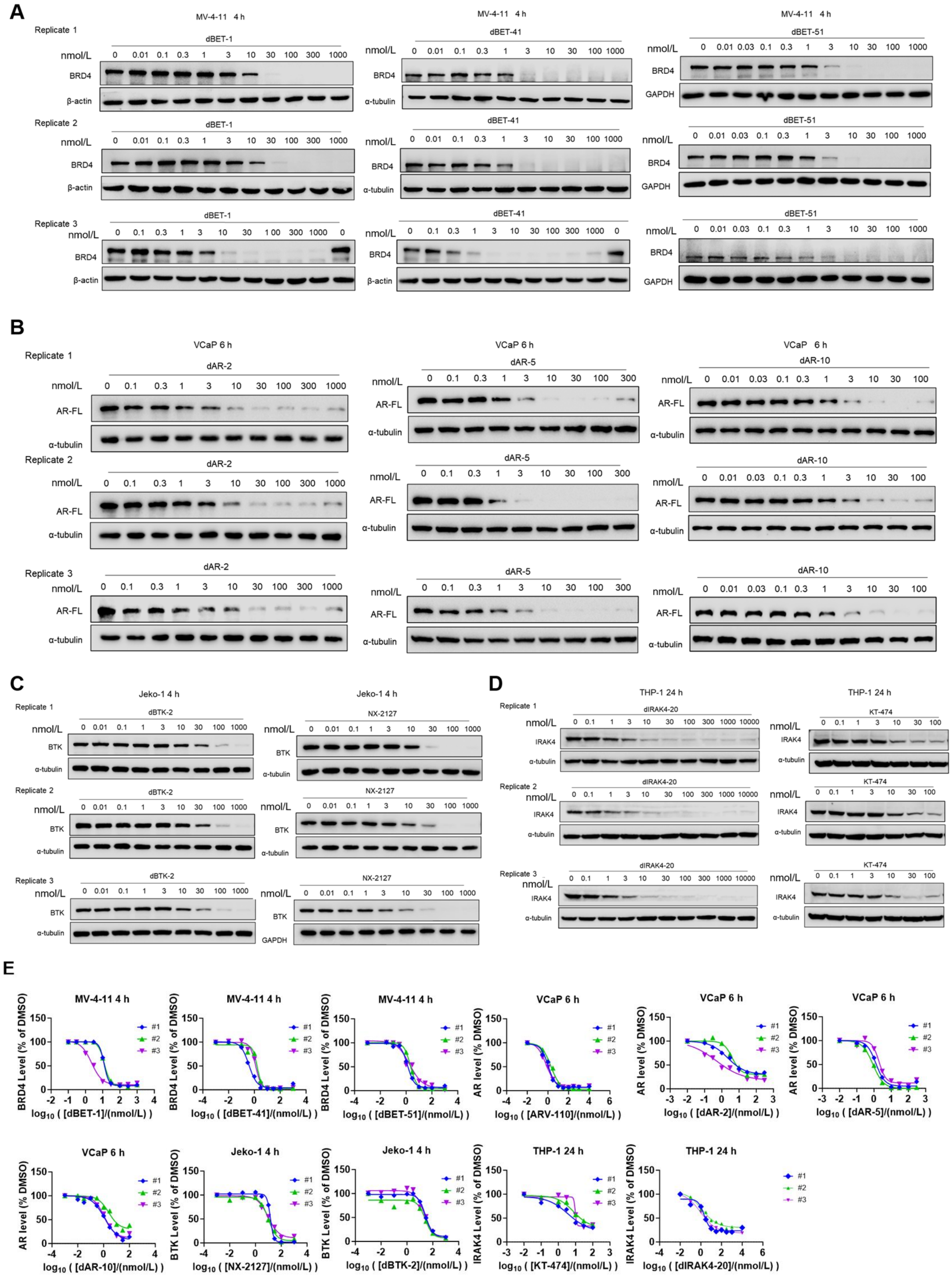

**Supplementary Figure 8.** Dose-dependent degradation induced by IDG-based and IMiD-based PROTACs in MV-4-11 (A), VCaP (B), Jeko-1 (C), and THP-1 (D) cells, analyzed by western blotting. (E) Dose–response degradation curves of the above PROTACs. Curves represent best-fit nonlinear regression of separate biologically independent experiments. $DC_{50}$ and $D_{max}$ values were derived from the fitted curves.

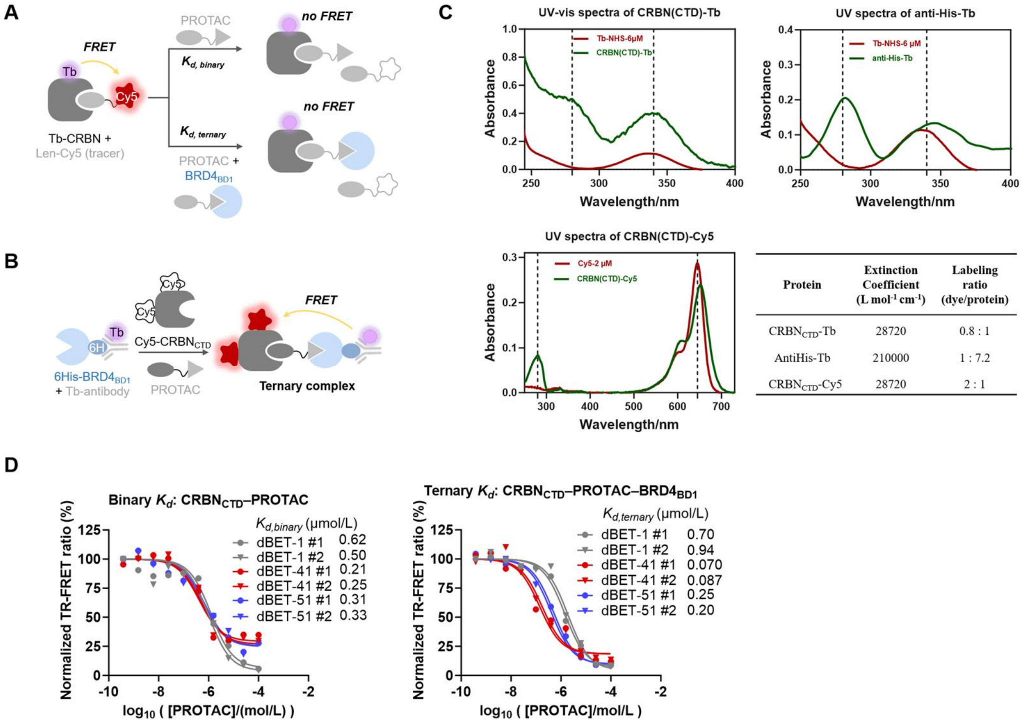

| Protein | Extinction Coefficient ($L\ mol^{-1}\ cm^{-1}$) | Labeling ratio (dye/protein) |
| --- | --- | --- |
| $CRBN_{CTD}$-Tb | 28720 | 0.8 : 1 |
| AntiHis-Tb | 210000 | 1 : 7.2 |
| $CRBN_{CTD}$-Cy5 | 28720 | 2 : 1 |

**Supplementary Figure 9.** (A) Schematic illustration of the HTRF competition assay used to quantify $BRD4_{BD1}$ cooperativity during PROTAC-induced ternary complex formation. Displacement of a Len-Cy5 tracer from Tb-labeled $CRBN_{CTD}$ was used to determine binary ($CRBN_{CTD}$–PROTAC) and ternary ($CRBN_{CTD}$–PROTAC–$BRD4_{BD1}$) binding affinities, enabling calculation of the cooperativity factor ($\alpha = K_{d,binary} / K_{d,ternary}$). (B) Schematic of the HTRF assay for direct detection of ternary complex formation. Tb-labeled anti-His antibody recognized 6His-tagged $BRD4_{BD1}$, whereas Cy5-labeled $CRBN_{CTD}$ served as the FRET acceptor. PROTAC-induced ternary complex assembly brings donor and acceptor fluorophores into proximity, producing measurable Tb-to-Cy5 energy transfer. (C) Photophysical characterization of fluorescently labeled protein conjugates used in HTRF assays. UV–visible absorption spectra of $CRBN_{CTD}$–Tb and anti-His–Tb conjugates show characteristic absorbance maxima at 280 nm (protein) and 340 nm (Tb fluorophore), whereas $CRBN_{CTD}$–Cy5 displays absorbance maxima at 280 nm and 645 nm (Cy5 fluorophore). Labeling ratios (dye/protein) were determined spectrophotometrically using established correction factors. Measurements were performed in PBS at 25 °C. (D) HTRF competition binding curves of dBET-1, dBET-41, and dBET-51 for CRBN in the absence or presence of $BRD4_{BD1}$. Curves represent nonlinear regression fits of two independent experiments shown individually.

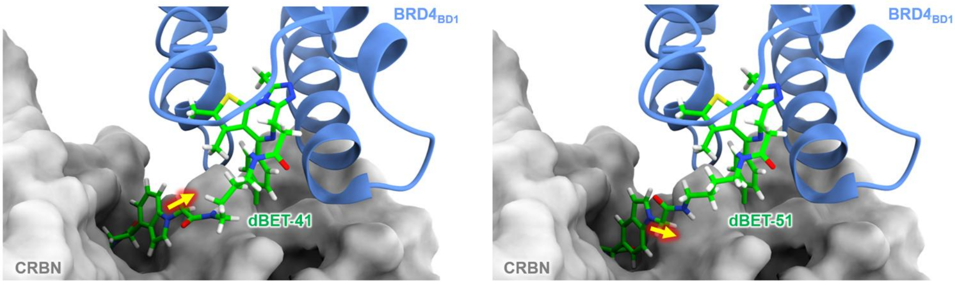

**Supplementary Figure 10.** Molecular docking models of dBET-41 and dBET-51 within the CRBN–dBET6–$BRD4_{BD1}$ ternary complex template (PDB: 6BOY). Yellow arrows indicate distinct orientations of the CRBN ligand exit vectors. A single-atom positional shift of the glutarimide attachment on the indolyl core alters PROTAC geometry at the CRBN–BRD4 interface, potentially contributing to differences in ternary complex cooperativity.

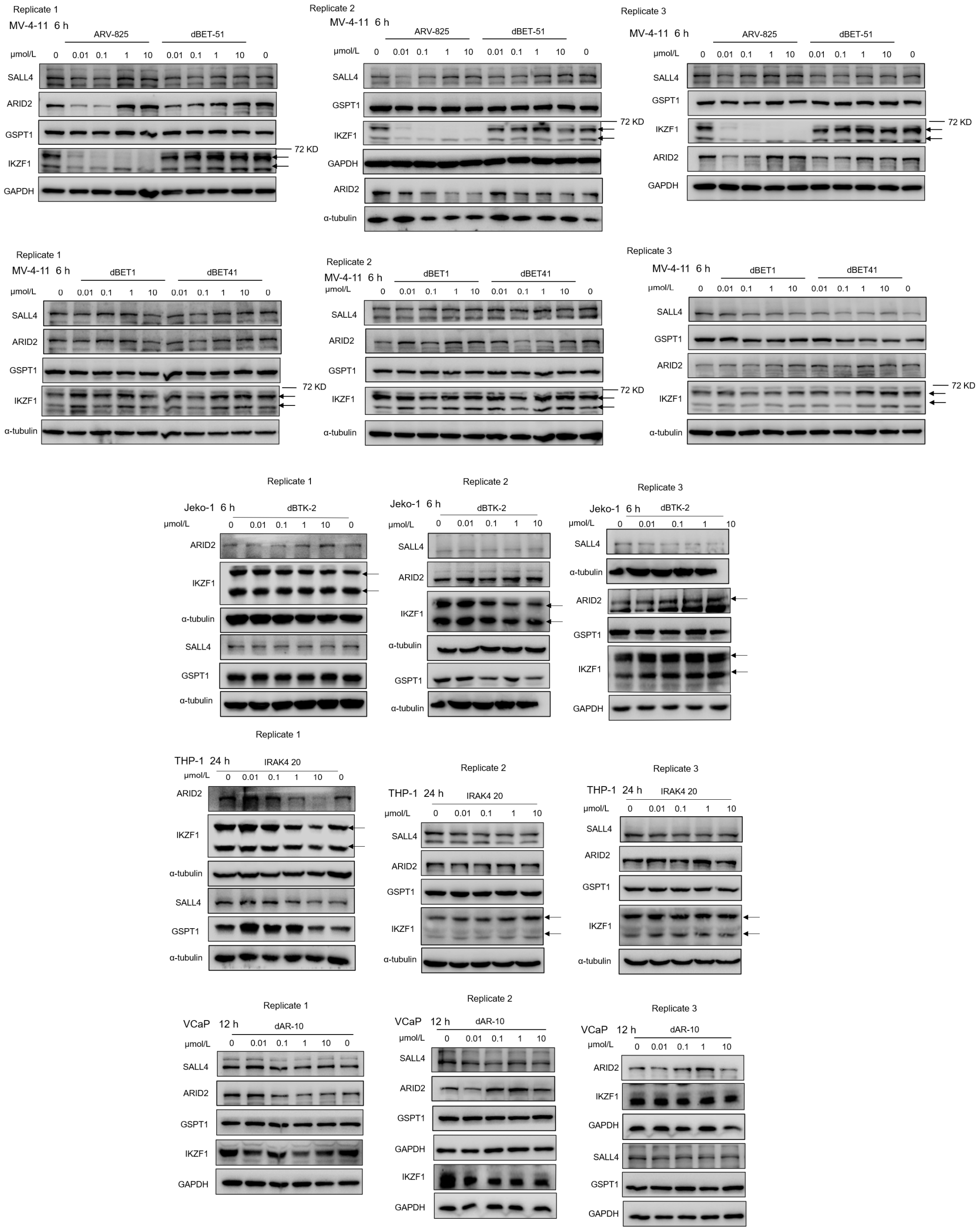

**Supplementary Figure 11.** Comparison of off-target degradation profiles between IDG-based and IMiD-based PROTACs. Relative protein levels of representative CRBN neo-substrates (ARID2, SALL4, GSPT1, and IKZF1) were quantified by Western blotting following treatment with indicated PROTACs.

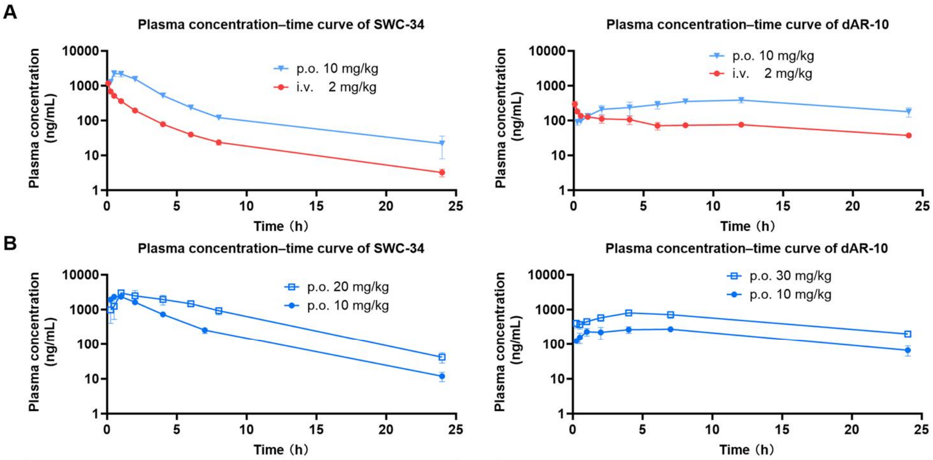

| **SWC-34** p.o. single dose | $C_{max}$ ng/mL | $T_{max}$ h | $AUC_{0-t}$ h*ng/mL |
| --- | --- | --- | --- |
| 10 mg/kg | 2362 ± 276 | 0.67 ± 0.17 | 10027 ± 1307 |
| 20 mg/kg* | 2997 | 1.00 | 22236 |

| **dAR-10** p.o. single dose | $C_{max}$ ng/mL | $T_{max}$ h | $AUC_{0-t}$ h*ng/mL |
| --- | --- | --- | --- |
| 10 mg/kg | 300 ± 44 | 5.33 ± 1.67 | 4549 ± 509 |
| 30 mg/kg** | 804 | 4.00 | 12336 |

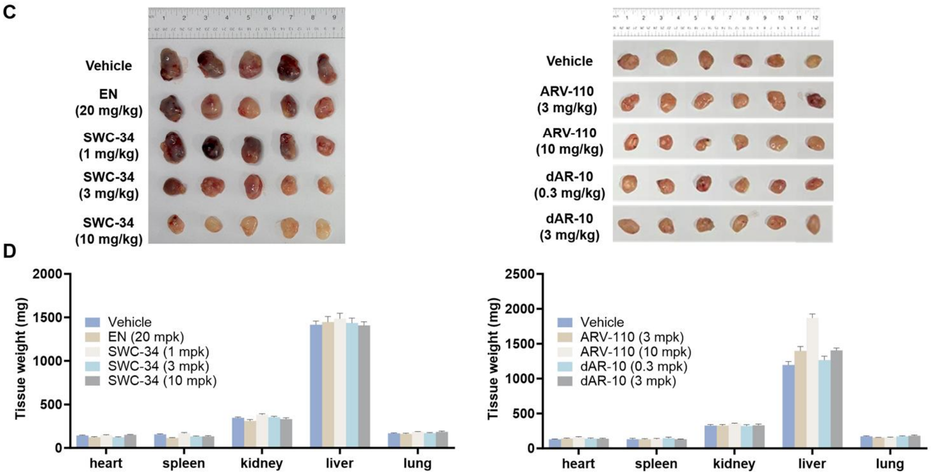

**Supplementary Figure 12.** Pharmacokinetic characterization and *in vivo* antitumor activity of IDG-based degraders. (A) Plasma concentration–time profiles of SWC-34 and dAR-10 in mice following intravenous (i.v., 2 mg/kg) and oral (p.o., 10 mg/kg) administration (n = 3). (B) Oral pharmacokinetic profiles at additional dose levels. SWC-34 following p.o. administration at 10 mg/kg (n = 3) or 20 mg/kg (n = 2). dAR-10 following p.o. administration at 10 mg/kg (n = 3) or 30 mg/kg (n = 2). *For the 20 mg/kg SWC-34 group, error bars represent range. **For the 30 mg/kg dAR-10 group, one animal was excluded from terminal-phase PK analysis because late time-point plasma concentrations (7 h and 24 h) were below the limit of quantification (BLOQ); PK parameters are therefore presented as mean values from the remaining two animals. (C) Representative tumors collected from VCaP castrated xenograft BALB/c nude mice after 24 days of once-daily oral treatment with SWC-34 or dAR-10. (D) Organ weights collected at study endpoint following treatment with SWC-34 (n = 5) or dAR-10 (n = 6). Data are mean ± SEM, and error bars represent SEM unless otherwise indicated.

#### Preparation procedure for final compounds

Full synthetic procedures and characterization will be provided upon peer-reviewed publication.
